# Support-Constrained Fourier Transform Traction Cytometry for Accurate and Efficient Cellular Traction Measurements

**DOI:** 10.64898/2026.12.13.770376

**Authors:** Jian Zhang

## Abstract

Traction force microscopy (TFM) is the most widely used method for quantifying cellular traction forces, yet efficiently obtaining reliable, interpretable, and comparable cellular traction measurements remains challenging. Here, support-constrained Fourier transform traction cytometry (cFTTC) is developed to combine the computational efficiency of Fourier-domain reconstruction with the accuracy and robustness provided by physically informed traction-support constraints. To the author’s knowledge, cFTTC is the first Fourier-accelerated TFM algorithm to directly solve the support-constrained regularized least-squares inverse problem. Using Fourier-accelerated preconditioned conjugate gradients (PCG), cFTTC efficiently obtains the optimal traction reconstruction from measured displacements under the specified regularization, with tractions confined to physically informed support regions. cFTTC was systematically benchmarked against conventional FTTC and real-space reconstruction using realistic simulations with known ground truth, including controlled displacement measurement errors and reconstruction-mask perturbations. cFTTC achieved real-space-like reconstruction accuracy with FTTC-like computational efficiency. Computational speedups can exceed three orders of magnitude over real-space reconstruction, while errors in total traction magnitude can be tenfold lower than those obtained with conventional FTTC.

## 1. Introduction

Mechanical interactions between cells and their surroundings are increasingly recognized for their critical roles in physiological processes, such as embryogenesis, tissue homeostasis, immune function, and tissue repair and regeneration, while disruption of these interactions can contribute to diseases including cardiovascular disorders, cancer, and fibrosis^1–3^. A major mechanism through which cells interact mechanically with their environment is the generation of traction forces, which transmit cellular contractile forces to the surrounding extracellular matrix (ECM). Through these forces, cells can actively sense and remodel the ECM, mediating reciprocal inside-out and outside-in mechanical signaling^4^. In the past three decades, several methods have been developed to quantify cellular traction forces, including traction force microscopy (TFM), micropillar arrays, and substrate-anchored molecular tension probes^5,6^.

Among these methods, TFM has become the most widely used approach for measuring cellular traction forces, owing in part to its relatively accessible experimental requirements^5^ and ability to map traction distributions on continuous substrates, such as polyacrylamide hydrogels with approximately linear-elastic properties and tunable stiffness over physiologically relevant ranges^7^. The continued development of traction reconstruction algorithms, together with their increasing accessibility through sharing among researchers and publicly available software, has further facilitated the widespread application of TFM^8^. Since the initial development of TFM in real space by Dembo and colleagues to reconstruct traction stresses from planar substrate deformations^9,10^, subsequent advances have improved its computational efficiency, reconstruction accuracy, and measurement capabilities. Early point-force approaches enabled the estimation of forces at individual focal adhesions (FAs)^11^, while the development and refinement of Fourier transform traction cytometry (FTTC) substantially accelerated traction reconstruction^12,13^. Meanwhile, advances in imaging and displacement measurement have enabled higher-resolution and more precise traction mapping^14,15^, complemented by improvements in traction reconstruction algorithms and regularization methods to suppress noise and improve accuracy^16,17^. TFM has also been extended to measure three-dimensional traction forces, with finite-element-based approaches providing additional flexibility for complex geometries and nonlinear materials^18,19^.

Despite these advances, TFM remains less routinely adopted in biological and biomedical laboratories than conventional molecular and imaging techniques, partly because conducting and interpreting force measurements still require specialized expertise^5,8^. Advances in imaging and automation have enabled more detailed traction measurements^14,20^. Nevertheless, efficiently obtaining accurate, reliable, and comparable cellular traction measurements to identify meaningful differences among cells and experimental conditions remains challenging ^21^. Conventional real-space TFM can restrict traction reconstruction to the physically defined cell footprint^22^, allowing the reconstructed forces to be directly associated with individual cells and their morphological features. Such methods are also often considered to provide more accurate traction reconstruction than conventional FTTC^8^. However, conventional real-space TFM can be computationally expensive because it involves assembling and solving large, dense systems of equations^22^, particularly when fine spatial sampling or large traction-reconstruction domains increase the number of unknowns. FTTC, on the other hand, substantially improves computational efficiency by transforming real-space convolution between the Green’s function and the traction field into multiplication in Fourier space, allowing the inverse problem to be solved independently at each spatial frequency^12,13^. However, conventional FTTC generally reconstructs traction forces across the entire computational field without restricting them to the cell footprint. Apparent traction forces outside the cell boundary can arise from amplification of displacement measurement errors as well as spatial spreading of reconstructed tractions associated with limited spatial resolution and regularization-induced smoothing^12,21,22^, complicating the interpretation and comparison of cell-specific traction measurements, such as total traction magnitude and average traction stress. A common approach to obtaining cell-specific measurements from FTTC is to quantify only the tractions within a mask defined by the cell outline^21,23,24^. However, masking at the boundary may discard part of the traction signal associated with genuine cell-generated forces.

To reduce this loss, some studies have suggested expanding the mask beyond the visible cell outline^23^, which may also account for small force-generating protrusions not captured by the visible cell outline. An expansion of approximately 10% has been suggested as a practical starting point^21^. Nevertheless, expanding the mask may also retain additional spurious tractions, and it remains unclear whether a 10% expansion is sufficient to preserve genuine traction signals or consistently improve measurement accuracy. Moreover, the effects of mask expansion depend on cell size and geometry, potentially changing both the included tractions and the area used to calculate quantities such as average traction stress. These variations can complicate the interpretation and comparison of cellular traction measurements.

Rather than restricting the traction field after reconstruction, a more desirable approach is to incorporate the prescribed traction support directly into the inverse problem while retaining the computational efficiency of FTTC. This requires identifying the traction distribution within the prescribed region that best explains the measured substrate displacements under the specified regularization, leading to the following support-constrained optimization problem (Eq. 1):

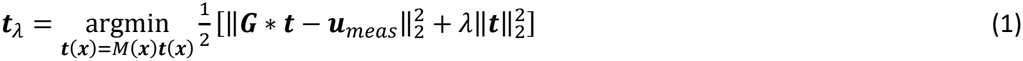

Here, ***t*** is the traction field, ***t****_λ_* is its regularized reconstruction, ***u****_meas_* is the measured substrate displacement field, ***G*** is the real-space Green’s tensor connecting traction (***t***) to displacement (***u***),* denotes convolution, *λ* is the regularization parameter, ***x*** denotes the coordinate in real space, and *M(**x**)* is a binary traction-support mask that can be defined by the cell footprint or more precise focal adhesion (FA) regions. Butler et al. proposed an iterative approach to incorporate the traction constraint into FTTC ^12^. Their method iteratively sets tractions reconstructed by FTTC outside the cell boundary to zero and replaces the exterior displacement measurements with displacements predicted from the reconstructed traction field. Although the method was reported to converge rapidly under the conditions examined, its convergence has not been mathematically established^24^. Moreover, even when converged, the method does not generally solve Eq. 1.

This study addresses this limitation by developing support-constrained FTTC (cFTTC) for two-dimensional traction reconstruction. To the author’s knowledge, cFTTC is the first Fourier-accelerated TFM algorithm that directly solves Eq. 1. By combining Fourier-domain operations, as in conventional FTTC, with preconditioned conjugate gradient (PCG) iterations, cFTTC achieves computational efficiency and accelerated and guaranteed convergence to the optimal regularized support-constrained solution (see Methods). cFTTC was systematically benchmarked against FTTC and real-space reconstruction using realistic simulations with known ground truth under controlled displacement measurement errors and traction-support perturbations, demonstrating FTTC-like computational efficiency and real-space-like reconstruction accuracy.

## 2. Results

### 2.1 cFTTC reconstructs high-resolution cellular traction stress maps accurately and efficiently

To address the challenges of accurately and efficiently reconstructing cellular traction forces at high spatial resolution from experimental measurements^21^, a cFTTC algorithm (Eq. 2, see Methods for more details) was developed.

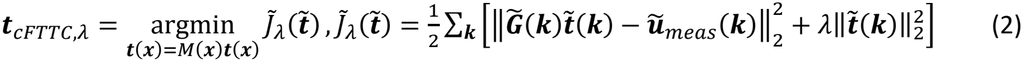

Here, ***t***_cFTTC,λ_ denotes the regularized constrained solution that minimizes the Fourier space objective function *J̃_λ_(**t̃**)*, ***k*** = (*k_1_*, *k_2_*) is the wavenumber vector in Fourier space, and a tilde (∼) denotes the Fourier transform. Similar to the original FTTC algorithm^12,13^, cFTTC uses the analytical Fourier-space Green’s tensor for a homogeneous, isotropic, linearly elastic, semi-infinite substrate (***G̃***(***k***)), allowing the traction-displacement relationship to be evaluated independently at each wavenumber. This approach avoids constructing the large, dense coefficient matrix in real space and the computationally expensive singular value decomposition (SVD) required for conventional real-space TFM inversion^13^, greatly increasing computational efficiency. Similar to real-space TFM algorithms, cFTTC directly incorporates known traction-support constraints, defined by either the cell boundary or segmented FA masks, into the regularized inverse problem by restricting the admissible traction fields to those satisfying ***t***(***x***) = *M*(***x***)***t***(***x***), thus directly solving the support-constrained inverse problem in Eq. 1 through its Fourier-space formulation in Eq. 2, under the assumption that cells only exert traction within the constrained support area^10,12^. By contrast, masked FTTC, which simply sets tractions outside the prescribed mask to zero after conventional unconstrained FTTC (denoted hereafter as raw FTTC), provides only an approximate solution to Eq. 2. Because the traction-support mask, *M(**x**)*, couples different wavenumbers after Fourier transformation, Eq. 2 cannot be solved independently at each wavenumber, as in raw FTTC. To address this problem, a PCG algorithm was adopted to solve the constrained inverse problem iteratively^25^, with an FTTC-like preconditioner applied in Fourier space to accelerate convergence, while mask application and other computationally inexpensive operations are performed in real space (see Methods for details).

To evaluate the performance of cFTTC, a synthetic cell model, similar to previously reported TFM simulation frameworks^16,27^ was developed (see Methods for details), except that the cell boundary and FA masks were extracted from a real migrating epithelial cell from published experimental data (Fig. S1A)^26^. The cell was placed in a 400 x 400-pixel computational domain with a pixel size of 0.25 µm (Fig. S1B). Traction forces were assumed to be exerted only at the measured FA locations and pointed approximately toward the cell centroid, with the prescribed integrated FA force magnitude scaled quadratically with its distance from the cell centroid and the prescribed maximum FA force parameter ranging from 1 to 10 nN (Fig. S1B). Traction stresses were distributed within each FA following an anisotropic Gaussian distribution, with additional modifications to introduce variations in force magnitude and direction and maintain overall force balance (Fig. 1A, Fig. S1B). Ground-truth displacements were calculated from the prescribed traction distribution using the real-space Green’s tensor, and then used to generate synthetic reference and deformed fluorescent bead images, mimicking the experimental images used as inputs for TFM analysis (Fig. 1B). A conventional particle image velocimetry (PIV) or digital image correlation (DIC)-based algorithm^21^ was then used to measure displacements from the synthetic bead images (Fig. 1B, Fig. S1C-D). This approach provides a realistic cellular TFM setting while also providing known ground truths for quantitative evaluation of reconstruction errors. The measured displacements were then used to reconstruct traction stress distributions using different inversion algorithms. The regularization parameter was selected by finding the corner of the L-curve using a geometric bending score (Fig. S1E), similar to approaches used previously^28,29^.

**Figure 1.**
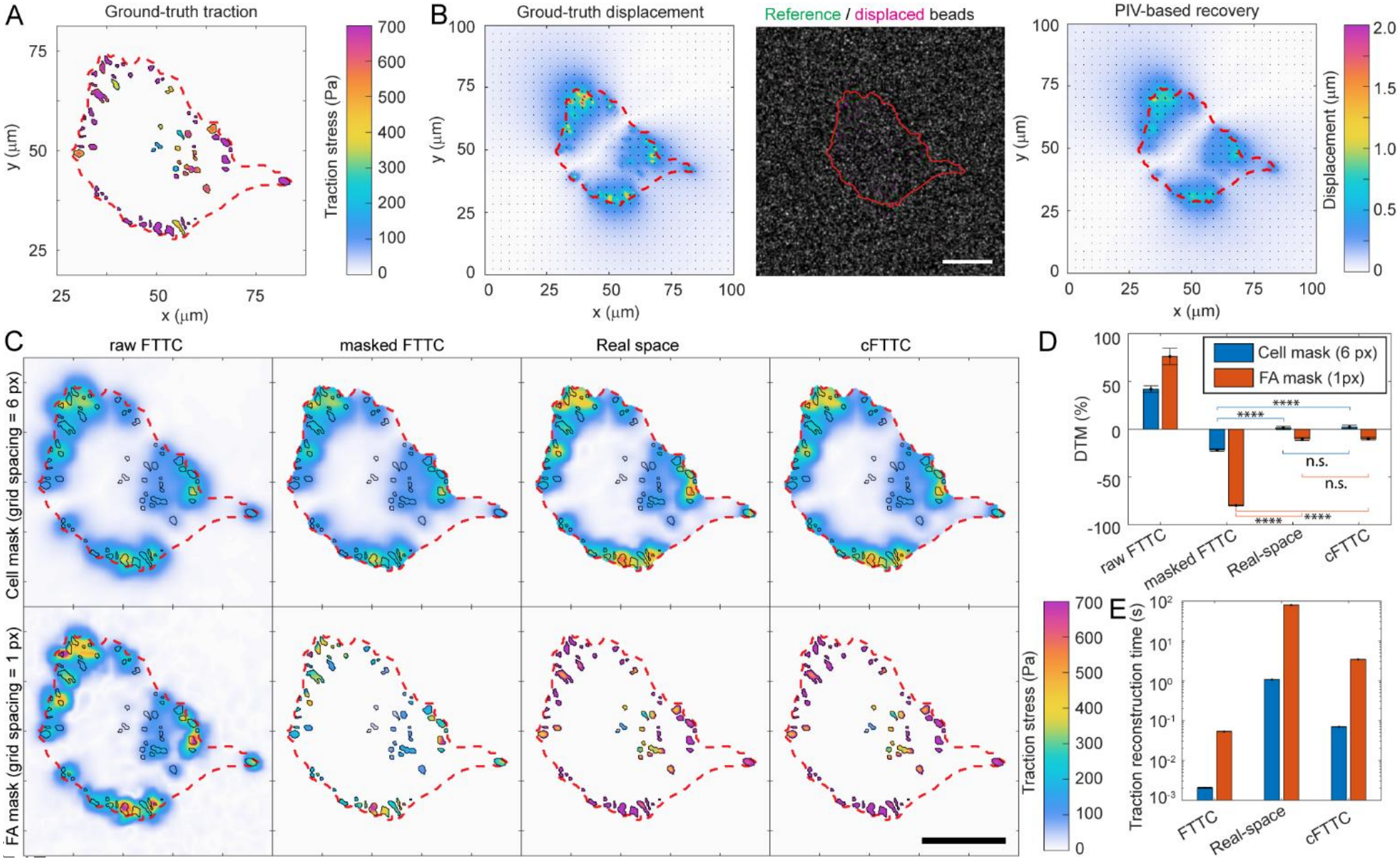
cFTTC enables fast and accurate high-resolution traction reconstruction. (**A**) Synthetic ground-truth traction stress distribution for a typical simulation with a prescribed maximum FA force of 10 nN. The cell boundary and segmented FAs are extracted from an RPE-1 cell^26^. (**B**) Ground-truth (left) and PIV-recovered (right) displacement heatmaps with overlaid displacement vectors, and an overlay image (middle) of synthetic beads with (magenta) and without (green) the applied traction shown in (A). (**C**) Traction stress heatmaps reconstructed from the PIV-recovered displacements in (B) at grid spacings of 6 pixels (1.5 µm) and 1 pixel (0.25 µm) using the cell and FA masks, respectively. These spacings correspond to the native PIV grid for cell-mask-based reconstruction and a finer grid to better resolve individual FAs for FA-mask-based reconstruction. (**D**) cFTTC exhibits small reconstruction errors in total traction magnitude, comparable to those from corresponding real-space TFM, and much smaller than those from corresponding masked FTTC. (**E**) Traction reconstruction times for the algorithms corresponding to data compared in (D). Dashed/solid red outlines indicate the cell boundary. Black outlines indicate FAs. Data are pooled from three independent random simulations, each with four different prescribed maximum FA force levels (1, 4, 7, and 10 nN), with N = 12 total simulations for each reconstruction algorithm group. Error bars represent S.E.M. Scale bar, 20 µm. Statistical significance is tested by two-sided t-tests, with Bonferroni correction for multiple comparisons. **** p < 0.0001; n.s., not significant.

As expected, raw FTTC, without constraints on traction support, reconstructed some traction outside the cell and FA masks, which was set to zero in the masked FTTC method for comparison with the support-constrained TFM algorithms (Fig. 1C). Both support-constrained TFM methods (real-space TFM and cFTTC) reconstructed traction distributions more concentrated at FAs, even with the less precise cell boundary mask (Fig. 1C). When the precise FA mask was used, both methods reconstructed traction distributions at FAs much closer to the ground truth than masked FTTC (Fig. 1A and C). Total cellular traction magnitude and the corresponding average traction stress (calculated by dividing the total magnitude by the cell area) are commonly reported TFM measurements^21^. Therefore, the deviation of traction magnitude (DTM) was used as the primary error metric, reporting the percentage deviation of the reconstructed total cellular traction magnitude from its ground-truth value^13^. Regardless of the masks used, masked FTTC substantially underestimated total traction, with the absolute values of DTM more than ten times those of real-space TFM and cFTTC in many tested conditions, whereas the differences between the latter two methods were small and often negligible (Fig. 1D, Fig. S1F). This is consistent with previous reports that FTTC tends to underestimate reconstructed traction magnitudes^13^. In addition to DTM, two additional error metrics were evaluated: traction normalized root-mean-square error (NRMSE), which quantifies reconstruction errors in the pixel-wise traction distribution, and FA-force NRMSE, which quantifies errors in the distribution of integrated FA forces. When the cell mask was used, real-space TFM and cFTTC generally showed moderate improvements over masked FTTC, whereas the improvements were more pronounced when the precise FA mask was used (Fig. S1F).

While cFTTC has traction reconstruction accuracy comparable to real-space TFM, it is much more computationally efficient because of its Fourier-based formulation (Fig. 1E, Fig. S1G). Among the three methods compared, FTTC remains the most efficient, followed by cFTTC. In the tested simulations, cFTTC was typically around 50 times slower than FTTC, largely because it requires multiple iterations, with a relatively stable iteration count across grid resolutions (Fig. S1H). The computational complexity of FTTC and each cFTTC iteration is approximately O(*U_DOF_* log *U_DOF_*)^30,31^, giving an overall complexity of O (*kU_DOF_* log U*_DOF_*) for cFTTC, where *U_DOF_* is the number of degrees of freedom (DOFs) in the displacement grid, and *k* is the number of iterations. By contrast, real-space TFM is the slowest, particularly at higher spatial resolutions, because of the computational cost of constructing and processing the large, dense coefficient matrix, ***G***_mat_. Matrix construction requires O(*U_DOF_T_DOF_*) operations, while SVD requires O(*U_DOF_T_DOF_*^2^), where *T_DOF_ < U_DOF_* is the number of DOFs within the traction support^31,32^. Consequently, assuming both DOFs scale with the inverse square of grid spacing and the iteration count of cFTTC remains relatively stable, a tenfold refinement of grid spacing increases the theoretical computational cost of FTTC and cFTTC by approximately two orders of magnitude, compared with six orders of magnitude for real-space SVD, the computationally limiting step in conventional real-space inversion. In practice, the inversion time for cell-constrained real-space TFM increased approximately 58,000-fold, from 0.17 s at 10-pixel (2.5 µm) grid spacing to 10,000 s at 1-pixel (0.25 µm) grid spacing (Fig. S1G). The corresponding increases were approximately 71-fold for cell-masked FTTC (from 7.5 × 10^-4^ to 5.3 × 10^-2^ s) and 96-fold for cell-constrained cFTTC (from 2.8 × 10^-2^ to 2.7 s) (Fig. S1G). Hence, even at a grid spacing of 0.25 µm, cFTTC reconstruction can be completed within a few seconds, whereas real-space TFM requires nearly three hours. Real-space inversion also has substantial memory requirements associated with storing and processing the large coefficient matrix, ***G***_mat_. For the simulated cells, ***G***_mat_ contained approximately 1.4 × 10^10^ entries (*T_DOF_* = 43,340, and *U_DOF_* = 320,000) for the cell mask case at 1-pixel grid spacing (Fig. S1I), requiring approximately 111 GB of RAM to store the matrix alone as a double-precision array in MATLAB, excluding additional memory needed for SVD.

In summary, using a realistic synthetic cell model, this study demonstrated that cFTTC reconstructs cellular traction forces with accuracy comparable to real-space TFM and often substantially better than masked FTTC, while retaining FTTC-like computational efficiency and requiring substantially less computational time than real-space TFM.

### 2.2 Traction reconstruction accuracy under Gaussian displacement noise depends on support precision and regularization

Displacement measurement noise is a major source of error in traction force reconstruction, as the ill-posed nature of the inverse problem can substantially amplify even small displacement errors^17,21^. To systematically investigate how displacement noise affects the reconstruction accuracy of different TFM algorithms, a smaller, simpler, and fully synthetic cell model was developed to enable repeated high-resolution real-space inversions at 1-pixel (0.25 µm) grid spacing, which would otherwise require substantial computational time (Fig. S1G). The model consisted of a circular cell with a diameter of 30 µm (120 pixels) and 12-24 evenly spaced peripheral FAs within a 240 × 240-pixel computational domain (Fig. 2A, Fig. S2A). Following approaches used in previous TFM simulation studies^13,33,34^, Gaussian noise was added directly to the ground-truth displacements, with a root-mean-square (RMS) magnitude ranging from 1% to 30% of the RMS displacement magnitude (Fig. S2B and C). Because L-curve-based selection of regularization parameters can be suboptimal and introduce additional reconstruction bias^17,21^, reconstructions were also performed without regularization to ensure that potential differences between the inversion algorithms were not obscured by the different regularization parameters selected (Fig. S2D).

**Figure 2.**
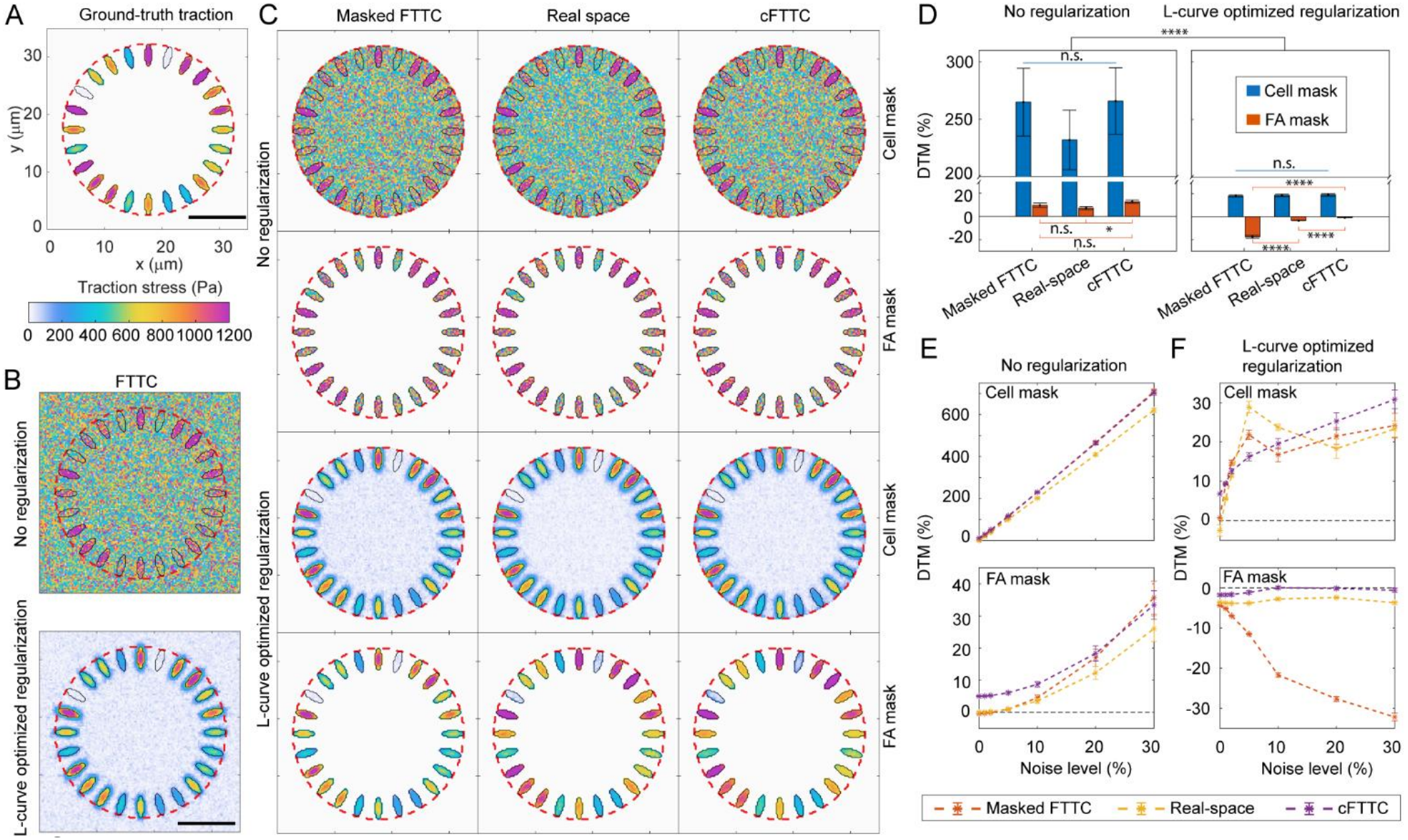
Reconstruction error comparison between different TFM algorithms with only Gaussian noise in measured displacements. (**A**) Ground-truth traction stress distribution for a typical simulation in a 30-µm-diameter synthetic cell with 24 evenly spaced peripheral FAs and a prescribed maximum FA force of 4 nN. (**B-C**) Traction stress heatmaps reconstructed using raw FTTC (B), and masked FTTC, real-space TFM, and cFTTC (C) with either the cell mask or the FA mask, with or without regularization, from ground-truth displacements corresponding to (A) with 20% Gaussian noise added. (**D**) Real-space TFM and cFTTC exhibit comparable DTMs to masked FTTC when a cell mask is used or when no regularization is applied. Real-space TFM and cFTTC exhibit much smaller absolute values of DTMs than masked FTTC in regularized reconstruction with an FA mask. N = 72 simulations for each group. (**E-F**) Total traction magnitude reconstruction error as a function of Gaussian noise level in measured displacements without (E) or with (F) regularization. N = 12 simulations for each data point. Dashed/solid red outlines indicate the cell boundary. Black outlines indicate FAs. Data are pooled from independent simulations with four different prescribed maximum FA force levels (1, 4, 7, and 10 nN), three different FA numbers (12, 18, and 24), and six different non-zero noise levels (1, 2, 5, 10, 20, and 30%). Error bars represent S.E.M. Scale bar, 10 µm. Statistical significance is tested by two-sided t-tests, with Bonferroni correction for multiple comparisons. * p < 0.05, **** p < 0.0001; n.s., not significant.

When the less precise cell mask was applied, all three methods produced comparable traction reconstruction errors, regardless of whether regularization was applied (Fig. 2B-F, Fig. S2E-H). Across the different error metrics, real-space inversion often resulted in slightly smaller but often non-significant reconstruction errors than cFTTC or masked FTTC when no regularization was applied. Similar results were observed when the precise FA mask was applied without regularization (Fig. 2C-E, Fig. S2E-G). One exception was FA-force NRMSE, where clear differences among the three methods were observed, with cFTTC producing the largest errors and real-space TFM the smallest (Fig. S2F). Nevertheless, these errors remained below 5% even at a Gaussian displacement-noise level of 30%, indicating relatively low sensitivity to the imposed Gaussian noise (Fig. S2F). Differences in the numerical formulations of the reconstruction methods may contribute to these small differences in reconstruction accuracy (see Discussion). By contrast, when the precise FA mask was applied with regularization, the differences among the three reconstruction methods became more apparent. Both cFTTC and real-space TFM achieved substantially higher reconstruction accuracy than masked FTTC, except at very low noise levels (Fig. 2B-D, F; Fig. S2E-F, H). cFTTC and real-space TFM showed comparable accuracy overall, with cFTTC performing slightly better in total traction recovery (Fig. 2D, F), real-space TFM in traction distribution (Fig. S2H), and both performing similarly in FA-force recovery (Fig. S2F). In summary, under homogeneous Gaussian displacement noise, the three reconstruction methods generally showed similar accuracy, with more substantial advantages of support-constrained reconstruction emerging when precise traction-support information was incorporated into the regularized inverse problem.

### 2.3 Support constraints improve traction reconstruction accuracy under realistic displacement errors

Unlike the homogeneous Gaussian noise examined above, displacement errors in real TFM measurements are often spatially heterogeneous, with substantial errors arising from bead-image-based displacement tracking, particularly in regions of large displacement gradients^15,35,36^. To investigate how these heterogeneous, tracking-dependent displacement errors affect traction reconstruction accuracy, synthetic bead images were generated from the ground-truth displacements of the circular synthetic cells described above (Fig. 3A-B). In addition to PIV, particle tracking velocimetry (PTV) and optical flow, both previously used in TFM, were also employed to recover displacement fields^15^. All three methods produced substantial, spatially heterogeneous displacement errors, especially near FAs with strong traction and large displacement gradients (Fig. 3C, Fig. S3A-B). Although the three displacement measurement methods showed slightly different error magnitudes, all exhibited a similar dependence on traction force magnitude. Displacement errors were relatively large at both low and high force magnitudes (Fig. S3C), likely because small displacements were difficult to measure reliably at low forces, whereas large local strain gradients compromised displacement tracking at high forces^15,36^.

**Figure 3.**
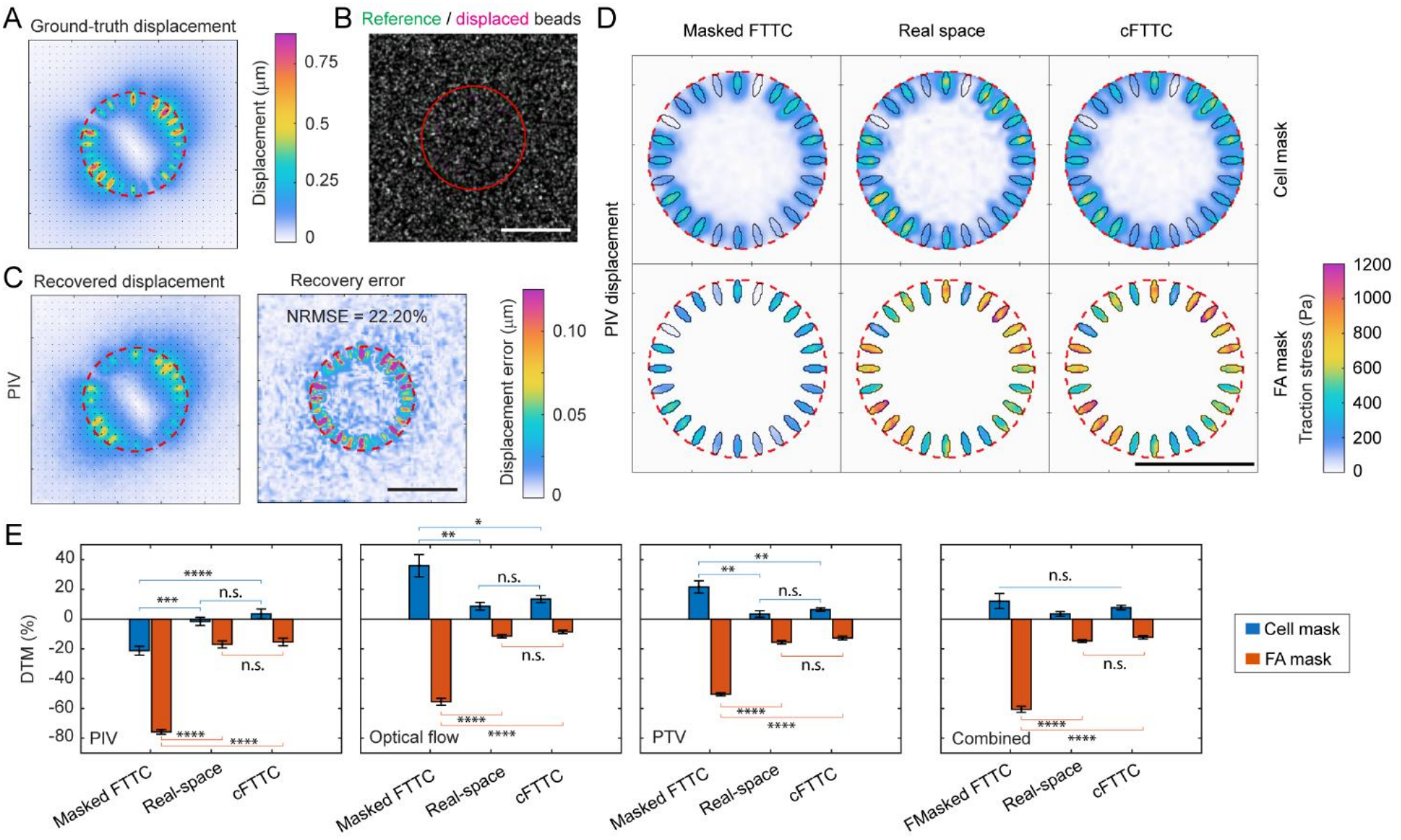
Reconstruction error comparison between different TFM algorithms with realistic displacement recovery errors. (**A-C**) Heatmaps of ground-truth (A) and PIV-recovered (C, left) displacements overlaid with displacement vectors, displacement recovery errors (C, right), and an overlay image (B) of synthetic beads with (magenta) and without (green) the applied traction shown in Figure 2A. (**D**) Traction stress heatmaps reconstructed from the PIV-recovered displacement fields in (C). (**E**) With either the cell or FA mask, cFTTC exhibits small reconstruction errors in total traction magnitude, comparable to those from corresponding real-space TFM and much smaller than those from corresponding masked FTTC, regardless of displacement recovery methods. N = 12 (PIV, optical flow, and PTV) or 36 (combined) simulations for each group. Dashed/solid red outlines indicate the cell boundary. Black outlines indicate FAs. Data are pooled from independent simulations with four different prescribed maximum FA force levels (1, 4, 7, and 10 nN), three different FA numbers (12, 18, and 24), and three different displacement recovery methods (PIV, optical flow, and PTV). Error bars represent S.E.M. Scale bar, 20 µm. Statistical significance is tested by two-sided t-tests, with Bonferroni correction for multiple comparisons. * p < 0.05, ** p < 0.01, *** p < 0.001, **** p < 0.0001; n.s., not significant.

Similar to the initial benchmark (Fig. 1), cFTTC and real-space TFM reconstructed traction distributions that more closely resembled the ground truth than masked FTTC, particularly when the precise FA mask was used (Fig. 3D, Fig. S3D-E). Across the tested force magnitudes, displacement tracking methods, and support masks, cFTTC and real-space TFM generally showed similar DTM values and performed significantly better than masked FTTC (Fig. 3E, Fig. S3F-G). In contrast to the results obtained under homogeneous Gaussian displacement noise, this improvement was evident even when only the cell mask was used. Interestingly, when the cell mask was applied, masked FTTC overestimated total traction magnitude using optical flow or PTV-derived displacements but underestimated it using PIV-derived displacements, suggesting that different displacement error patterns can affect FTTC reconstruction results (Fig. 3E). For the pixel-wise traction and integrated FA-force distributions, differences among the three reconstruction methods were relatively small when the less precise cell mask was used (Fig. S3F-G). When the precise FA mask was applied, masked FTTC consistently underestimated total traction, likely because a substantial portion of the reconstructed traction was discarded during post-reconstruction masking (Fig. 3D, Fig. S3D-E). By contrast, cFTTC and real-space TFM achieved significantly higher reconstruction accuracy across all three metrics, including total traction magnitude, pixel-wise traction distribution, and integrated FA-force distribution, with negligible differences between the two methods (Fig. 3E, Fig. S3F-G). Overall, these results demonstrate that under spatially heterogeneous displacement errors arising from bead-image tracking, cFTTC and real-space TFM achieve comparable reconstruction accuracy and both significantly outperform masked FTTC, particularly when precise traction-support information is available.

### 2.4 Support-constrained TFM methods are less sensitive to mask inaccuracies than masked FTTC

Previous studies have reported that inaccuracies in the prescribed traction-support region can cause substantial errors in traction reconstruction^12,13,21^. To investigate how inaccuracies in the masks affect reconstruction accuracy, cell and FA masks were systematically dilated or eroded by up to 5 µm and 1 µm, respectively (Fig. 4A-C). When the perturbed cell masks were applied, dilation generally had less impact on total traction magnitude and traction distribution than erosion. Dilated masks tended to overestimate total traction magnitude, whereas eroded masks tended to underestimate it (Fig. 4D, F; Fig. S4). This is expected because dilation expands the admissible traction region, potentially including additional traction arising from displacement noise, whereas erosion excludes regions containing true traction. Overall, in terms of total traction magnitude, cFTTC and real-space TFM were less sensitive to cell-mask dilation and erosion than masked FTTC, and both achieved higher reconstruction accuracy under most conditions (Fig. 4F, Fig. S4C-D). The previously suggested 10% cell-boundary expansion^21^ reduced DTM errors in some PIV-based reconstructions but generally increased reconstruction errors (Fig. S4D). The differences among the three methods were less pronounced for traction distribution errors, although cFTTC and real-space TFM often exhibited smaller errors than masked FTTC when mask perturbations were reasonably small (Fig. S4C-D). Similarly, when the FA masks were dilated or eroded, cFTTC and real-space TFM were less sensitive to mask perturbations and generally achieved higher reconstruction accuracy across all three metrics (Fig. 4E, G; Fig. S5). While traction-distribution errors increased with FA-mask perturbations in general, cFTTC and real-space TFM showed smaller errors than masked FTTC under most conditions.

**Figure 4.**
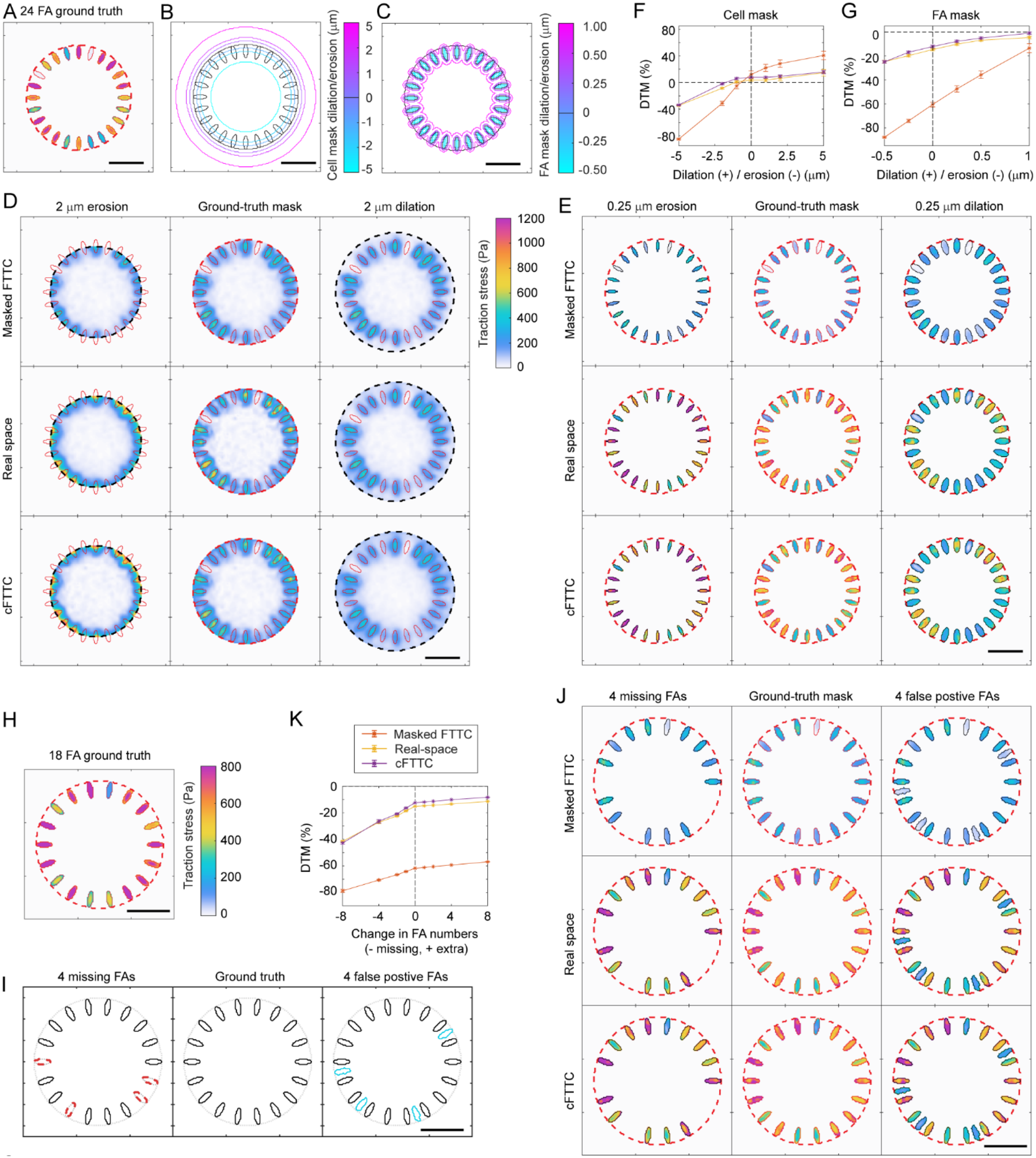
Effects of traction-support mask inaccuracies on reconstruction accuracy. (**A**) Ground-truth traction stress distribution of the same simulation shown in Figure 2A. (**B-C**) Schematic of the dilated and eroded cell masks (B) and FA masks (C). (**D-E**) Typical traction stress heatmaps reconstructed from perturbed cell masks (D) and FA masks (E) using PIV-based displacement recovery, corresponding to the ground-truth traction shown in (A). (**F-G**) Total traction magnitude reconstruction errors are less sensitive to dilation or erosion of the cell mask (F) or FA mask (G) with cFTTC and real-space TFM than with masked FTTC (p < 0.0001, comparison of slopes). (**H**) Ground-truth traction stress distribution for a typical simulation in a 30-µm-diameter synthetic cell with 18 evenly spaced peripheral FAs and a prescribed maximum FA force of 4 nN. (**I**) An example of perturbations to the FA mask with four missing FAs (red) or 4 false-positive FAs (cyan). (**J**) Typical traction stress heatmaps reconstructed from perturbed FA masks shown in (I) using PIV-based displacement recovery, corresponding to the ground-truth traction shown in (H). (**K**) cFTTC and real-space TFM consistently exhibit smaller errors in total traction magnitude than masked FTTC across the tested numbers of missing or false-positive FAs (p < 0.0001 by two-sided t-tests, with Bonferroni correction for multiple comparisons). N = 36 simulations for each data point. Red outlines indicate the ground-truth mask, whereas black outlines indicate the perturbed masks. Data are pooled from independent simulations with four different prescribed maximum FA force levels (1, 4, 7, and 10 nN), three different FA numbers (12, 18, and 24) for dilation and erosion tests or a fixed FA number (18) with three different random simulations for the missing and false-positive FA tests, and three different displacement recovery methods (PIV, optical flow, and PTV). Error bars represent S.E.M. Scale bar, 10 µm.

In addition to inaccurate mask boundaries, experimentally determined FA masks may contain missing or false-positive adhesions due to imaging, labeling, or segmentation artifacts^37^. To investigate the effects of these errors, 1-8 FAs of the same size were arbitrarily removed from or added to the FA mask of a 30-µm-diameter cell containing 18 ground-truth FAs, followed by traction reconstruction using the synthetic bead-image approach described above (Fig. 4H-J, Fig. S6A-D). Similar to the dilation and erosion tests, cFTTC and real-space TFM showed smaller errors in total traction magnitude than masked FTTC under all tested conditions (Fig. 4K, Fig. S6E). The two support-constrained methods also showed smaller errors in FA-level and pixel-wise traction distributions, although their advantages decreased when larger numbers of FAs were missing or falsely included (Fig. S6E). This is likely because increasing numbers of incorrect adhesions make the support mask less informative.

Together, these results demonstrate that although imperfect support masks generally increase traction reconstruction errors, cFTTC and real-space TFM remain less sensitive to mask inaccuracies and achieve higher reconstruction accuracy than masked FTTC under most tested conditions.

## 3. Discussion

Using simulations that mimic experimental TFM measurements, with systematically controlled displacement-error patterns and traction-support mask perturbations, this study demonstrates that cFTTC combines the computational efficiency of FTTC-type algorithms^12^ with the improved reconstruction accuracy achieved by incorporating physically meaningful traction-support constraints^10,13^. By solving the inverse problem in Fourier space, conventional unconstrained FTTC (denoted as raw FTTC in this study) reduces the computational complexity from approximately O(*N³*) for dense SVD-based real-space inversion (e.g., boundary-element methods (BEM)^10,13^) to O(*N log N*) for FTTC^30–32^, where *N* is the number of DOFs in the reconstruction grid, assuming that the displacement and traction DOFs increase proportionally. However, unlike support-constrained real-space TFM, conventional FTTC does not explicitly constrain traction support. Apparent traction forces outside the physically defined support can therefore occur even with regularization, complicating the interpretation and comparison of cellular traction measurements^21^ and thereby limiting the broader application of TFM^8^. Masked FTTC is a simple approach to address this issue^21,23,24^. However, while the regularized FTTC solution minimizes the unconstrained objective function and thus provides the traction field that best explains the measured displacements under the specified regularization, post-reconstruction masking does not generally minimize the same objective subject to the traction-support constraint. Thus, masked FTTC provides an approximate rather than an optimal support-constrained solution, and the present study demonstrates that it often yields larger reconstruction errors than the optimal solution obtained using support-constrained real-space TFM or cFTTC. Other approaches have also been developed to improve traction reconstruction by incorporating spatial information about force generation. Point-force TFM can improve reconstruction accuracy by restricting traction forces to a finite number of FA locations, but requires accurate identification of individual adhesions and cannot resolve the spatial distribution of traction stresses within each FA or reconstruct spatially distributed tractions using only a cell-boundary mask^11,13^. More recently, Bayesian TFM incorporating cell-boundary-dependent force priors has been proposed, but relies on additional assumptions about traction magnitude and direction with respect to the cell morphology and solves a different optimization problem, providing at most an approximate solution rather than the optimal solution of Eq. 1^38^. Thus, an approach capable of efficiently reconstructing spatially distributed tractions using either a cell boundary or a more precise FA mask remains desirable. The cFTTC algorithm developed in this study adopts an iterative approach to obtain the support-constrained solution, similar to Butler’s original iterative constrained FTTC^12^. However, Butler’s iterative approach does not guarantee convergence because the spectral radius of its iteration matrix is not necessarily smaller than one, so errors may amplify during iteration^39^ (see Methods for details). Although Butler et al. reported rapid convergence, implementation of Butler’s iterative approach diverged quickly in many of our simulations (Fig. S7). Moreover, even when Butler’s iteration converges, the resulting solution is not guaranteed to be the solution of Eq. 1 (see Methods for details). By contrast, cFTTC uses the well-established PCG algorithm to solve Eq. 2, ensuring convergence to the optimal support-constrained solution within a finite number of iterations in exact arithmetic^25^. cFTTC further uses an FTTC-like preconditioner in Fourier space to accelerate convergence, while FFT-based computation maintains a computational cost of O(*N log N*) per iteration. To the author’s knowledge, cFTTC is the first TFM method to obtain the optimal regularized traction reconstruction that best explains the measured displacements within a physically defined traction-support region while retaining FTTC-like computational efficiency.

This study demonstrates that cFTTC and real-space TFM, both of which directly solve the support-constrained inverse problem, generally achieve comparable or better reconstruction accuracy than masked FTTC across the conditions investigated, with greater improvements under more experimentally realistic displacement-error conditions. However, the extent of this advantage depends on the spatial characteristics of displacement errors and regularization (Figs. 2-3). When a less precise cell-boundary mask is used with spatially homogeneous Gaussian displacement errors, which represent a simplified approximation of experimental displacement errors, the reconstruction errors of the different methods are relatively similar. By contrast, when the same cell mask was used with the more realistic bead-recovered displacement fields containing spatially heterogeneous errors, support-constrained TFM methods often showed much smaller deviations in total traction magnitude than masked FTTC. The extent of this improvement also varied among the displacement-recovery methods (Fig. 3E). Spatially heterogeneous displacement errors can distort the displacement patterns associated with true cellular tractions, causing the corresponding reconstructed traction distributions to extend beyond their true support. Such traction spreading may differ in magnitude and spatial distribution among displacement-recovery methods^36^, and the amount of traction subsequently discarded during post-reconstruction masking also depends on the prescribed mask. These findings highlight the importance of including realistic heterogeneous displacement errors in TFM benchmarking, rather than relying on Gaussian noise alone, as is still common^15,34,35^. Hence, improved bead imaging and tracking may reduce heterogeneous displacement errors, potentially narrowing the performance differences between masked FTTC and support-constrained TFM, consistent with their similar performance under homogeneous Gaussian noise when the cell mask was used. When precise FA masks are used, support-constrained TFM methods consistently achieved more accurate total traction magnitude reconstruction than masked FTTC, except when homogeneous Gaussian displacement errors were used without regularization. Due to the linearity of FTTC and most conventional TFM reconstruction methods for a given regularization parameter and support mask, the reconstructed traction field is the superposition of the contributions from true displacements and displacement errors^13,21^. In conventional FTTC, homogeneous Gaussian displacement errors produce approximately homogeneous traction errors superimposed on the traction reconstructed from the true displacements. When no regularization is applied, assuming consistency between the forward and inverse numerical models, the traction reconstructed from the true displacements remains confined to the FAs, so post-reconstruction masking retains the true traction contribution while removing traction errors outside the FA mask. This is similar to support-constrained TFM, which also retains the true traction contribution within the prescribed support, explaining the relatively small differences between the methods under these conditions. By contrast, regularization suppresses high-spatial-frequency components of localized tractions, causing the traction reconstructed from the true displacements using conventional FTTC to spread outside the FA mask^21^. Subsequent masking removes part of this true traction contribution, with potentially greater losses when the more restrictive FA mask is applied rather than the cell mask. This leads to worse performance compared with support-constrained TFM, which restricts the reconstructed tractions to the prescribed support during inversion, with or without regularization. Regarding traction reconstruction at individual pixels or FAs, when a less informative cell mask was used, support-constrained TFM did not always clearly outperform masked FTTC even when regularization was used. Restricting tractions that explain the true displacements to the prescribed support can substantially improve total traction magnitude reconstruction, but a less precise cell mask provides limited information to guide the spatial distribution of tractions within the mask. Moreover, support-constrained reconstruction also confines traction contributions arising from displacement errors within the mask, whereas post-reconstruction masking discards some of these error-induced tractions. Thus, the improvement in local traction reconstruction may be limited when the benefit of the support information is outweighed by the additional error contributions retained within the mask. More generally, the optimal solution of the regularized inverse problem in Eq. 1 is not necessarily the solution closest to the ground-truth traction when the measured displacements contain substantial errors. Nevertheless, when a more informative, precise FA mask was provided, support-constrained reconstruction generally outperformed masked FTTC in both pixel-wise and FA-wise traction reconstruction when regularization was applied, under both homogeneous Gaussian and spatially heterogeneous displacement errors. This is consistent with previous point-force TFM studies demonstrating the benefits of known FA locations for force reconstruction^13^, although FA-based reconstruction is experimentally more demanding than cell-mask-based reconstruction because it requires accurate identification of individual FAs^21^. Nevertheless, under systematic mask perturbations to generate inaccurate masks, including severe mask erosion that produced distorted traction reconstruction when the true traction-support regions were excluded (Fig. S4C, 2- and 5-µm erosions), support-constrained TFM methods still outperformed masked FTTC in general (Figs. S4-S6). In sum, this study demonstrated that cFTTC, like the real-space support-constrained TFM, outperforms masked FTTC in diverse realistic error modes, especially when reporting total traction magnitude or when precise support information is available.

Measurement noise in displacement fields can be substantially amplified during traction reconstruction, even with regularization ^21^. Assuming Gaussian-type noise and zeroth-order L2 Tikhonov regularization with parameter *λ* ≥ 0, pixel-wise traction NRMSE approximately follows the regularization-dependent noise-scaling relationship, 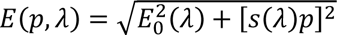. Here, *p* denotes the imposed displacement-noise level (%), *E₀(λ)* represents the baseline traction NRMSE (%) reflecting reconstruction bias, and *s(λ)* is the noise-amplification coefficient. For regularized reconstructions, *λ* was selected using the L-curve corner for each traction reconstruction. Consistent with previous reports^21^, regularization substantially reduced noise amplification but also introduced bias in the reconstructed traction, as reflected by the smaller *s* and larger *E₀* in the fitted noise-scaling curves (Fig. S2G-H). Because both *E₀* and *s* depend on *λ*, selecting different regularization parameters across noise levels can reduce the accuracy of the scaling fit. Indeed, when a fixed *λ*, calculated as the mean of the selected regularization parameters across noise levels, was used, the scaling relationship fitted the simulation results more closely (Fig. S2H). Zeroth-order L2 Tikhonov regularization was adopted because it is widely used in TFM and permits an analytical Fourier-space solution at each wavenumber in conventional FTTC^13,21^. Other approaches, including L1 and mixed L1/L2 regularization, have also been used to improve the reconstruction of localized traction forces and suppress background traction^16,17^. However, unlike conventional L2-regularized FTTC, spatial-domain L1-regularized TFM cannot be solved directly at each Fourier wavenumber and generally requires iterative optimization, with additional computational cost^17,21^. The baseline reconstruction error can also remain nonzero without regularization. In this study, ground-truth displacements were generated using the real-space Green’s tensor (see Methods), avoiding the periodic boundary artifacts associated with Fourier-space forward calculations^12^. The inconsistency between the real-space forward model used to generate displacements and the Fourier-space model used for traction inversion contributes to nonzero traction reconstruction errors for FTTC and cFTTC even at zero displacement noise (Fig. S2G). Conversely, when ground-truth displacements were generated using the Fourier-space forward model, real-space inversion exhibited nonzero errors at zero displacement noise (Fig. S2I). These reciprocal comparisons identify forward-inverse model inconsistency as one source of baseline reconstruction bias. This inconsistency may also explain the larger zero-noise traction and FA-force NRMSE of FA-constrained cFTTC compared with FA-masked FTTC, as cFTTC must account for the model discrepancy using tractions confined within the FAs, whereas post-reconstruction masking can discard discrepancy-induced tractions outside the FAs (Figs. S2F-G). In sum, while regularization controls the tradeoff between noise amplification and reconstruction bias, differences in numerical formulation can introduce additional baseline errors. Under realistic bead-recovered displacement errors and regularization, however, these additional errors are generally small relative to the overall reconstruction error, consistent with the similar accuracy achieved by cFTTC and real-space support-constrained TFM (Figs. 2–3).

The main advantage of cFTTC compared with conventional real-space TFM is its substantially greater computational efficiency as the number of traction reconstruction DOFs increases. For a 100 × 100 μm computational field containing a centered cell, cFTTC was approximately 3,800-fold faster than real-space inversion on a 400 × 400 grid with 0.25 μm spacing, compared with only sixfold faster on a 40 × 40 grid with 2.5 μm spacing using a cell mask (Fig. S1G). Although a 400 × 400-pixel image is relatively small for optical microscopy, traction reconstruction on a comparable grid can already be computationally demanding for conventional real-space TFM. This computational challenge becomes even greater when finer spatial sampling is needed for high-resolution traction measurements, such as those aimed at resolving forces at small focal adhesions^16^, or when larger fields of view are required. Both can substantially increase reconstruction DOF, further highlighting the computational advantage of cFTTC against real-space inversion. The reconstruction-grid spacing does not necessarily determine the achievable spatial resolution of TFM, which also depends on the spatial sampling and accuracy of measured substrate displacements, often influenced by the density and tracking accuracy of fiducial beads embedded in the substrate^13,16^. In this study, displacements obtained using PIV, PTV, and optical flow were interpolated onto common computational grids to facilitate comparisons among reconstruction methods, although real-space inversion does not inherently require regularly gridded displacements or traction nodes. For example, the native PIV displacement spacing was 3-6 image pixels, whereas traction reconstruction was performed on grids as fine as one pixel. While interpolating measured displacements onto finer grids does not provide additional displacement information to improve effective traction resolution and may introduce interpolation-related errors^16^, reconstructing traction fields on finer grids using interpolated displacements generally helps reduce traction distribution errors compared with interpolating traction fields reconstructed on coarser grids (Fig. S1F). Moreover, using the same displacement inputs and computational grids allows direct comparisons of reconstruction accuracy and efficiency among methods. Overall, cFTTC combines the reconstruction accuracy of real-space support-constrained TFM with FTTC-like computational efficiency, enabling efficient, accurate, and spatially detailed traction mapping.

## 4. Methods

### Generation of synthetic traction fields from a real cell

To generate realistic synthetic traction stress fields, the outline of a retinal pigment epithelial cell (RPE-1 cell) migrating on a two-dimensional substrate was extracted from a previous work^26^ and used as the cell mask. The corresponding focal adhesion (FA) mask was extracted from immunofluorescence images of the FA-associated proteins vinculin and zyxin using ImageJ (National Institutes of Health). The extracted cell and FA masks were subsequently processed using custom scripts in MATLAB (MathWorks). The cell centroid was positioned at the center of a 400 × 400-pixel computational domain with a pixel size of 0.25 µm, corresponding to a 100 × 100 µm^2^ field of view.

Synthetic traction forces were assigned to individual FAs based on their geometry and distances from the cell centroid. Briefly, a maximum integrated FA force, *f_max_*, was selected from a range of 1 to 10 nN for FAs with an area smaller than 5 µm^2^, consistent with previously reported force magnitudes^40,41^. Connected FA regions larger than 5 µm^2^ were considered potentially merged FAs, and the maximum integrated forces were scaled according to the estimated number of constituent FAs, *f_max, i_* = *f_max_ ceil* (*A_i_*/*A_0_*), where *A_i_* is the area of the *i*-th FA region and *A_0_* = 5 µm^2^. Given that peripheral FAs often exert greater forces than centrally located FAs^42,43^, the prescribed integrated FA force was further scaled quadratically with its distance from the cell centroid, *f_i_* = *f_max,i_*(*r_i_*/*r_max_*)^2^, where *r_i_* is the distance between the centroid of the *i*-th FA and the cell centroid, and *r_max_* is the largest such distance among all FAs. The force direction, ***e****_i_*, was initially assigned toward the cell centroid. For each FA, the traction stress magnitude was spatially distributed using an anisotropic Gaussian weight function^16^ aligned with the principal axes of the FA, *w*_*i*_(***x***) = 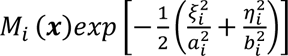, where *M_i_(**x**)* is the binary mask of the *i*-th FA on the global coordinates ***x*** = (*x₁*, *x₂*), *ξ_i_* and *η_i_* are the local coordinates along its major and minor axes, respectively, and *a_i_* and *b_i_* are the corresponding semi-axis lengths estimated from the FA geometry. The stress assigned at each pixel was ***t****_i_(**x**) = γ_i_w_i_(**x**)**e**_i_*, where *γ_i_* is a normalization coefficient chosen such that the magnitude of the spatial integral of ***t****_i_* over the *i*-th FA equals *f_i_*.

To introduce variability among simulations, random perturbations were applied to the integrated force magnitude (*f_i_*) and direction for each FA (***e****_i_*). *f_i_* was multiplied by a normally distributed random factor with a mean of 1 and a standard deviation of 0.5, with a positive lower bound imposed to prevent negative or near-zero forces. ***e****_i_* was perturbed by normally distributed angular deviations with a standard deviation of 15°. Finally, assuming mechanical force equilibrium, a spatially uniform corrective traction vector was subtracted from all pixels within the combined FA mask such that the total integrated traction force over the computational domain was zero.

### Generation of fully synthetic traction fields

To generate fully synthetic traction fields for systematic and controlled comparisons, a circular cell with a diameter of 30 µm was placed at the center of a 240 × 240-pixel computational domain with a pixel size of 0.25 µm, corresponding to a 60 × 60 µm^2^ field of view. Elliptical FAs with a radial (major) semi-axis of *a_i_* = 2 µm and a tangential (minor) semi-axis of *b_i_* = 0.75 µm, consistent with previously reported FA dimensions^44,45^, were evenly distributed along the cell periphery, with their outermost points reaching the cell boundary. A total of 12, 18, or 24 FAs were used in different simulations. Synthetic integrated FA forces and pixel-level traction stresses were prescribed following the same general approach described above. For the anisotropic Gaussian traction stress distribution, the Gaussian standard deviations along the radial and tangential directions were set to *a_i_/c* and *b_i_/c*, respectively, where *c* is a cutoff factor controlling the spatial spread of traction stress before truncation at the elliptical FA boundary. A cutoff factor of *c* = 1.1 was used for all fully synthetic simulations, following a similar truncated Gaussian traction distribution approach reported previously^16^.

### Generation of ground-truth displacement fields

Ground-truth displacement fields were generated from the synthetic traction stress fields described above, primarily using a real-space forward elasticity model to avoid periodic artifacts near the computational domain boundaries associated with discrete Fourier-transform calculations^12^. The substrate was assumed to be a homogeneous, isotropic, linearly elastic, semi-infinite half-space with a Young’s modulus of *E* = 5 kPa and a Poisson’s ratio of *ν* = 0.48, representative of soft polyacrylamide hydrogel substrates used in traction force microscopy (TFM)^46^. The in-plane displacement field at the substrate surface was calculated by spatially integrating the contributions from the prescribed traction stress field using the Boussinesq Green’s function, analytically integrated over rectangular pixel elements as previously described^47^. The calculations were performed using custom MATLAB scripts on the respective computational grids with a pixel size of 0.25 µm. The resulting displacement fields were used as the ground truth for subsequent simulations of displacement recovery and traction reconstruction. The ground-truth substrate strain magnitude was calculated as the Frobenius norm of the two-dimensional strain tensor, 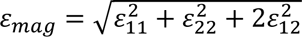, where 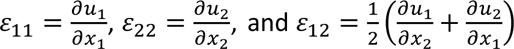, with the spatial derivatives evaluated numerically from the simulated displacement field ***u*** = (*u_1_*,*u_2_*).

In some simulations, a Fourier-space forward model was also used for comparison. The Fourier transforms of the traction stress components were multiplied by the corresponding Fourier-space Green’s tensor, followed by an inverse Fourier transform to obtain the displacement fields^13,48^. The resulting displacement fields were used to evaluate the effects of forward-model selection on traction reconstruction accuracy.

### Generation of synthetic measured displacement fields by adding Gaussian noise

To systematically evaluate the effects of displacement measurement noise on traction reconstruction accuracy, synthetic measured displacement fields were generated by adding independent homogeneous Gaussian noise to both components of the ground-truth displacement fields, following similar approaches reported previously^13,33^. The relative noise level was defined as the root-mean-square (RMS) magnitude of the added displacement noise normalized by the RMS magnitude of the ground-truth displacement field, *p* = 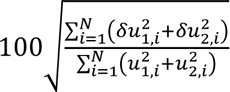, where p denotes the noise level in percent, *δu_1_* and *δu_2_* are the added noise in the two displacement components, *u_1_* and *u_2_* are the corresponding ground-truth displacements, all evaluated at the *i*-th pixel, and *N* is the total number of pixels. Noise levels of 0-30% were tested. For each noise level, the prescribed RMS noise magnitude was calculated from the RMS magnitude of the ground-truth displacement field and the specified noise percentage. The resulting value, divided by √2, was used as the standard deviation of the Gaussian distribution to independently generate random noise for each displacement component at every pixel. The noisy displacement fields were then used for traction reconstruction.

### Generation of synthetic fluorescent bead images

Pairs of synthetic fluorescent bead images representing the undeformed (reference) and deformed substrate configurations were generated using custom MATLAB scripts, following similar approaches reported previously^15,16,27^. Fluorescent beads with a diameter of 0.20 µm were randomly distributed at subpixel positions, with an average density of approximately 2.5-3.0 beads/µm², comparable to previously reported bead densities in TFM studies^14^. The fluorescence signal from each bead was represented by a Gaussian intensity distribution accounting for the finite bead size and optical blurring, with randomly varied fluorescence intensities among individual beads. The reference image was generated from the original bead positions, while the corresponding deformed image was generated by displacing individual beads according to the ground-truth displacement field, bilinearly interpolated at each bead center. To simulate fluorescence imaging conditions, background fluorescence, Poisson photon noise, and Gaussian detector noise were introduced. The resulting images had a pixel size of 0.25 µm and were stored as 16-bit grayscale images.

### Displacement recovery from synthetic bead images

Displacement fields were recovered from pairs of synthetic fluorescent bead images using three established approaches: particle image velocimetry (PIV), optical flow, and particle tracking velocimetry (PTV). PIV was performed using PIVlab in MATLAB^49^, based on multipass image cross-correlation. Optical flow, which has also been applied to displacement measurements in TFM^15^, was implemented using the Farnebäck optical-flow algorithm available in MATLAB^50^. PTV was performed using the correlation-based bead-tracking algorithm from a previously developed MATLAB TFM software^16,51^.

The main parameters for each method were selected through preliminary parameter sweeps using a representative synthetic bead-image pair with known ground-truth displacements. The main parameters tested included interrogation-window sizes for PIV, pyramid levels and filter size for optical flow, and correlation length, maximum allowable displacement, and tracking parameters for PTV. Parameter combinations were evaluated based on the normalized RMS error (NRMSE) of recovered displacements, calculated as the RMS difference between the recovered and ground-truth displacement vectors, normalized by the RMS magnitude of the ground-truth displacement field, and settings providing reasonably low displacement errors were selected. These settings were not necessarily optimal for all simulation conditions, as systematic optimization of displacement-recovery methods was not the purpose of this study and ground-truth-based parameter optimization is generally not feasible for experimental measurements. Displacement vectors recovered using PIV and PTV were interpolated onto the full-resolution image grid using natural-neighbor interpolation, while optical flow directly provided dense displacement fields.

### Traction reconstruction algorithms

Traction stresses were reconstructed in MATLAB with custom scripts using four approaches: real-space inversion, Fourier Transform Traction Cytometry (FTTC), support-constrained FTTC (cFTTC), and Butler-style iterative FTTC. All methods assumed a homogeneous, isotropic, linearly elastic, semi-infinite substrate characterized by Young’s modulus *E* and Poisson’s ratio *ν*. For consistent comparison, the measured displacement fields were sampled onto the specified traction reconstruction grids with grid spacings of 1 to 10 pixels on the larger real-cell-derived computational domain, and the fine displacement fields (with grid spacing of 1 pixel) were always used for the smaller fully synthetic simulations. Zeroth-order Tikhonov regularization was used to suppress noise amplification, with regularization parameters selected using the L-curve method unless otherwise specified.

### Real-space traction reconstruction

Real-space traction reconstruction was performed based on the continuous displacement-traction relationship (Eq. 3) described by the Boussinesq Green’s tensor for an elastic half-space (Eq. 4)^13^. Here, ***u****(**x**)* and ***t****(**x**′)* denote the displacement and traction stress vectors at positions ***x*** = (*x₁*, *x₂*) and ***x****′* = (*x₁*′, *x₂*′), respectively; *Ω* is the substrate surface, 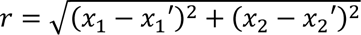 is their Euclidean distance, and *δ_i_ⱼ* is the Kronecker delta, with *i, j* ∈ {1, 2}.

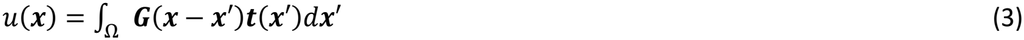

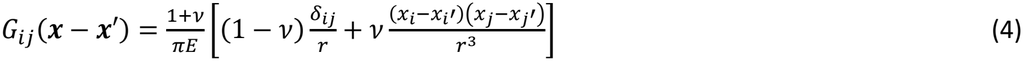

For discrete reconstruction, the displacement at each measurement position was expressed as the sum of contributions from the traction elements within the prescribed cell or FA mask (Eq. 5). Assuming uniform traction within each element, the corresponding Green’s tensor was integrated analytically over the element area, using the same approach as the real-space forward model^47^ (Eq. 6). The resulting 2 × 2 matrices ***K****ₘₙ* were assembled into the 2*M* × 2*N* dense forward coefficient matrix ***G****_mat_* (Eq. 7). Here, ***u****ₘ* is the displacement at the *m*-th measurement position, ***t****_n_* is the uniform traction within the *n*-th traction element, and *Aₙ* is the area of that element. In the matrix equation, ***u****_vec_* and ***t****_vec_* denote the displacement and traction components stacked into vectors of lengths 2*M* and 2*N*, where *M* and *N* are the numbers of measurement positions and supported traction elements, respectively.

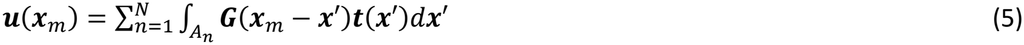

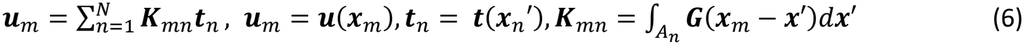

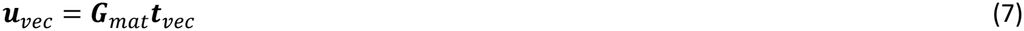

Traction stresses were recovered by minimizing the regularized least-squares objective *J_λ_(**t**_vec_)* (Eq. 8), where ***u***_meas_ is the measured displacement vector, and *λ ≥ 0* is the regularization parameter. The inverse problem was solved using singular value decomposition (SVD) with MATLAB Regularization Tools^52^. The forward coefficient matrix ***G****_mat_* and its SVD were precomputed and reused for repeated reconstructions.

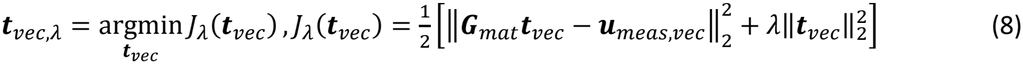

### Raw FTTC and masked FTTC

Raw FTTC was implemented following previously established methods^13^, with MATLAB code adapted from a publicly available implementation^53^. Briefly, the displacement-traction relationship in Fourier space and the Fourier-space Green’s tensor are given by Eqs. 9 and 10, where the tilde (∼) denotes the Fourier transform, and ***k*** = (*k_1_*, *k_2_*) is the spatial wavevector.

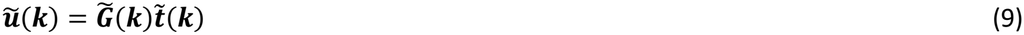

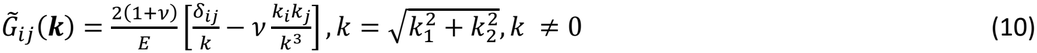

Traction stresses were recovered by minimizing an L2-regularized least-squares objective *J̃_λ_(**t̃**)* (Eq. 2) in Fourier space (Eq. 11).

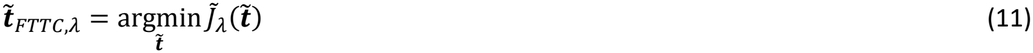

Setting the gradient of the objective function to zero yielded the normal equation at each wavevector (Eq. 12), where ***H****_λ_* is the regularized Hermitian normal matrix, ***I*** is the identity matrix, and † denotes the conjugate transpose.

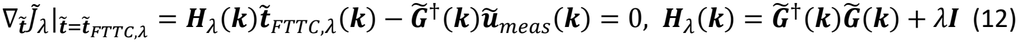

The analytical solution (Eq. 13) was calculated independently at each wavevector, followed by an inverse Fourier transform to obtain the traction stress fields in real space.

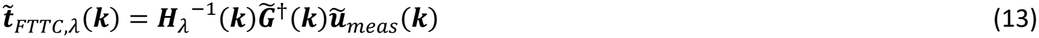

To evaluate traction reconstruction and compare with support-constrained TFM algorithms, the traction stress fields reconstructed using raw FTTC were additionally masked by either the cell mask or the FA mask, ***t****_masked_*(***x***) = *M*(***x***)***t****_FTTC_*,*_λ_*(***x***), consistent with the general consideration of spatially restricted traction stresses in TFM^21^. Here, *M*(***x***) is the binary mask, equal to 1 inside the prescribed region and 0 elsewhere. This post-reconstruction approach, denoted as masked FTTC, does not impose spatial constraints during Fourier-space inversion.

### cFTTC

Unlike masked FTTC or Butler’s iterative approach^12^, cFTTC directly minimizes the same Fourier-space objective function as raw FTTC (Eqs. 2 and 11), subject to the prescribed cell or FA traction-support constraint (Eq. 14).

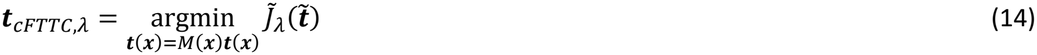

Projecting the gradient of the FTTC objective (Eq. 12) onto the admissible traction support and setting it to zero yields the constrained normal equations (Eq. 15). Here, *A* denotes the constrained normal-equation operator, ***b*** is the corresponding right-hand side, and ℱ and ℱ⁻¹ represent the forward and inverse Fourier transforms, respectively. Multiplication by *M* enforces the prescribed traction support in real space.

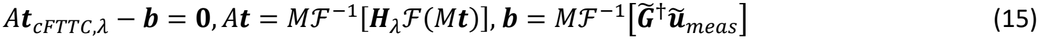

The normal-equation system was solved using the preconditioned conjugate gradient (PCG) algorithm, as described previously^25^. The initial estimate was the masked FTTC reconstruction. At each PCG iteration (Eq. 16), the normal-equation operator *A* was evaluated using Fourier transforms, with ***H****_λ_* applied in Fourier space using the same Fourier-transformed Green’s tensor as FTTC, retaining the computational efficiency of Fourier-based operations^13^. The normal-equation residual was preconditioned by applying ***H****_λ_^-1^* in Fourier space, followed by masking in real space (Eq. 17). For *λ* > 0, both ***H****_λ_* and ***H****_λ_^-1^* are Hermitian positive definite. These properties are preserved under transformation into real space and orthogonal projection onto the admissible traction-support space. Consequently, both the constrained normal-equation operator (Eq. 15) and the preconditioning operator (Eq. 17) are Hermitian positive definite on this space, satisfying the conditions for PCG convergence to the unique solution^25^. This preconditioning aims to accelerate PCG convergence by improving the eigenvalue clustering of the constrained normal-equation system, as demonstrated in related spatially constrained convolution problems^54^. The traction field was then updated using the standard PCG recurrence relations, where *i* is the iteration index; ***r****_i_*, ***z****_i_*, and ***p****_i_* denote the normal-equation residual, preconditioned residual, and conjugate search direction, respectively; *α*_i_ and *β*_i_ are the iteration coefficients; and ⟨·,·⟩ denotes the real-space inner product summed over both traction components and all grid points. Iterations terminated when the relative L2 change in traction stresses between consecutive iterations was below 10⁻⁶ or after a maximum of 300 iterations.

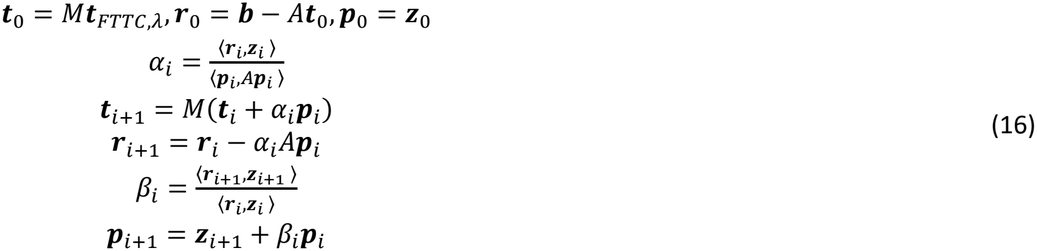

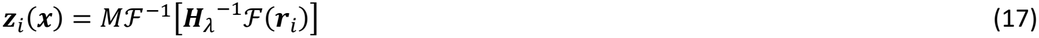

Unlike cFTTC, masked FTTC does not generally satisfy the constrained normal equations (Eq. 15).

Although raw FTTC satisfies the unconstrained normal equations (Eq. 12), applying the mask afterward does not generally preserve this condition because spatial masking and the Fourier-space normal operator do not commute. Substituting the masked FTTC solution into Eq. 15 yields a generally nonzero residual, ***r*** (Eq. 18).

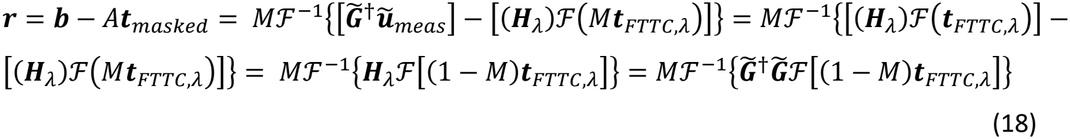

### Butler-style iterative FTTC

Butler-style iterative FTTC was implemented based on the approach originally introduced by Butler et al.^12^, with the main modification that regularized FTTC was used at each iteration instead of the original unregularized FTTC. Briefly, at each iteration *i*, 1) traction stresses were reconstructed using regularized FTTC and set to zero outside the prescribed cell or FA mask, ***t****_i_* = *M*ℱ^−1^[***H****_λ_*^−1^***G̃***^†^***ũ****_i_*], 2) the resulting traction field was then used to predict substrate displacements using the FTTC forward model, 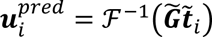 for the subsequent iteration, the predicted displacements inside the mask were replaced with the original measured displacements, while those outside the mask were retained, 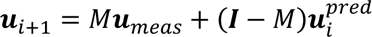. These steps were repeated with ***u***_0_ = ***u****_meas_*, using the same convergence criterion as cFTTC.

Combining these operations yields the traction iteration equation (Eq. 19), where *B* is the iteration operator.

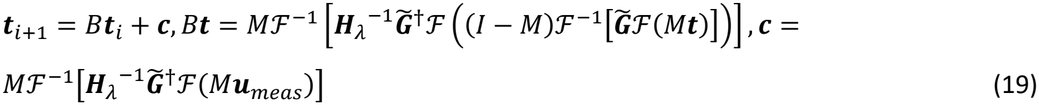

Convergence of this iteration is not guaranteed because the spectral radius *ρ*(*B*), defined as the maximum absolute eigenvalue of *B*, is not necessarily smaller than one^39^. When *ρ*(*B*) exceeds one, traction errors can be amplified between iterations, leading to divergence.

Furthermore, even if the iteration converges, its fixed-point value, ***t***_*_, satisfies Eq. 20, which differs from the constrained normal equations of cFTTC (Eq. 15).

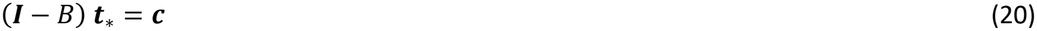

Consequently, convergence of Butler-style iterative FTTC does not guarantee minimization of the constrained objective function in Eq. 14.

### L-curve selection of regularization parameters

Regularization parameters were selected for each traction force reconstruction using the L-curve method^28^ unless otherwise stated. The L-curve was constructed by plotting the reconstructed traction norm ‖***t****_λ_*‖_2_ against the displacement residual norm ‖***u****_pred_*_,*λ*_ − ***u****_meas_*‖_2_. Here, ***u****_pred,λ_* denotes the displacement field predicted from the traction stresses reconstructed using regularization parameter *λ*. For automated corner identification, regularization parameters were logarithmically spaced in an initial candidate range. The resulting L-curve was evaluated on linear axes, as previously employed in TFM^24^ and smoothed using a three-point moving average. To bring the two axes to comparable scales for geometric analysis, each axis was centered by subtracting its median and normalized using a scale factor based on its interquartile range or overall spread. The normalized curve was then resampled into 50-200 uniformly spaced points along its arc length using shape-preserving piecewise cubic interpolation. The corner was identified using a local triangle-based geometric bending criterion, similar to previously established geometric L-curve corner-detection approaches^29^. Briefly, for each resampled point at index *i*, a triangle was formed using that point and two neighboring points at indices *i* − *k* and *i* + *k*, where *k* was approximately 5% of the total number of resampled points. The geometric bending score was calculated as twice the triangle area divided by the distance between the two outer vertices, equivalent to the perpendicular distance of the central point from the line connecting its neighbors. The point with the maximum bending score, excluding the outermost 5% of the curve, was selected as the corner, and the corresponding interpolated regularization parameter was used. If the selected parameter was within two orders of magnitude of either boundary of the candidate range, the range was extended by two orders of magnitude in the corresponding direction and the corner was recalculated, with up to three successive extensions.

### Smoothing of traction maps for visualization

For visualization, traction fields reconstructed on coarse grids (grid spacing > 1 pixel) were smoothed by natural neighbor interpolation onto the original fine-resolution grid. The complete traction fields were interpolated first, followed by application of the original fine-resolution cell or FA mask to eliminate traction values outside the prescribed support. Raw FTTC remained unmasked.

### Quantification of traction reconstruction errors

Reconstructed traction fields were compared with the corresponding ground-truth fields on the original fine-resolution grid. For coarse-grid reconstructions, the traction fields were interpolated onto the original fine grid using natural neighbor interpolation, without applying an additional fine-resolution support mask. For DTM and traction NRMSE, calculations were performed over the entire fine-resolution computational domain. Here, ***t***_rec_(***x***) and ***t****_true_*(***x***) denote the reconstructed and ground-truth traction vectors at grid location ***x***, respectively.

### Deviation of traction magnitude (DTM)

The DTM was calculated as the signed relative difference between the total reconstructed and ground-truth traction magnitudes (Eq. 21), following previously established approaches in TFM^13,14^. Negative and positive DTM values indicate underestimation and overestimation of the total traction magnitude, respectively.

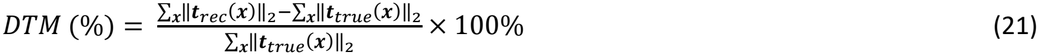

### Traction NRMSE

Traction NRMSE was calculated as the RMS difference between the reconstructed and ground-truth traction vectors, normalized by the RMS magnitude of the ground-truth traction field (Eq. 22), as previously described^33^. This metric accounts for errors in both traction magnitude and direction.

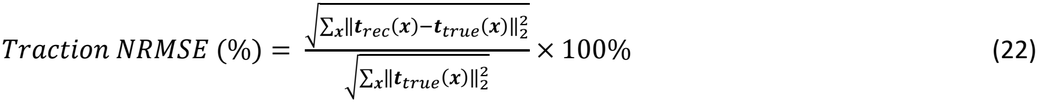

To characterize the dependence of traction NRMSE on displacement noise, a square-root scaling relationship was adopted based on the bias-variance decomposition of expected squared reconstruction error in regularized linear inverse problems. For fixed regularization, the expected squared error consists of squared bias and noise-induced variance, with the latter proportional to the squared displacement-noise level^55^. Increasing Tikhonov regularization generally increases regularization-induced bias while reducing noise amplification^56^. The mean traction NRMSE was fitted as a function of displacement-noise level using nonlinear least squares (Eq. 23).

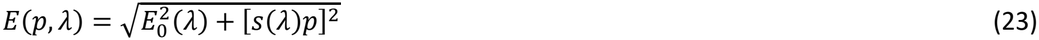

Here, *p* denotes the imposed displacement-noise level (%), *E₀(λ)* represents the baseline traction NRMSE (%) reflecting reconstruction bias, and *s(λ)* is the noise-amplification coefficient. The mean NRMSE was calculated across simulation realizations and force levels.

### FA-force NRMSE

FA-force NRMSE was calculated to quantify the accuracy of reconstructed integrated force vectors at individual FAs. The ground-truth and reconstructed force vectors for each FA were calculated by integrating their respective traction fields over the ground-truth FA region (Eqs. 24 and 25), where *ΔA* denotes the fine-grid pixel area, and *i* is the FA index. FA-force NRMSE was calculated as the normalized RMS difference between reconstructed and ground-truth FA force vectors (Eq. 26), where *N_FA_* is the number of FAs, and ***F****_rec,i_* and ***F****_true,i_* denote the reconstructed and ground-truth integrated force vectors of the *i*-th FA, respectively.

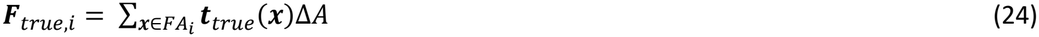

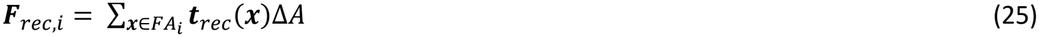

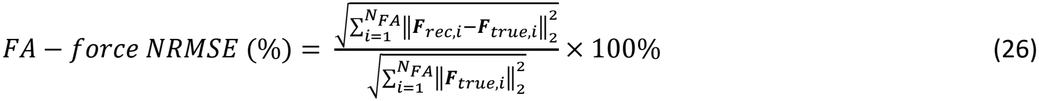

### Computational implementation and mask processing

All simulations and traction reconstructions were performed in MATLAB (version R2025a) on a workstation equipped with an AMD Ryzen Threadripper Pro 7975WX 32-core CPU (4.00 GHz) and 512 GB RAM. Traction inversion runtime was defined as the total computation time required to reconstruct the traction stress field from the input displacement field, including construction and SVD of the coefficient matrix for real-space TFM, measured using MATLAB’s ***tic*** and ***toc*** functions.

The cell and FA masks were mapped onto each reconstruction grid using max pooling. For a reconstruction grid spacing of *n* pixels, each coarse-grid mask value was set to 1 if any pixel within the corresponding *n* × *n* region of the original mask was 1, and 0 otherwise. This procedure could alter mask boundaries and merge neighboring FAs at coarse grid spacings.

To evaluate the effects of inaccuracies in reconstruction masks, the original cell and FA masks were independently dilated or eroded using Euclidean distance transforms, with prescribed boundary changes of −5 to +5 μm for cell masks and −0.5 to +1 μm for FA masks. The effects of missing or additional FAs were evaluated by randomly removing complete FAs or adding FAs at randomly selected positions midway between neighboring original FAs. All mask perturbations affected only the reconstruction support, while the ground-truth traction and displacement fields remained unchanged.

### Statistical analysis

Nonparametric statistical tests were used unless data were tested to be normal and variances were similar for groups being compared. Two-sided tests were used wherever applicable. Statistical significance was identified if the tested *p*-value was smaller than 0.05(*), 0.01(**), 0.001(***), or 0.0001 (****). When multiple pairwise comparisons were performed, an appropriate correction method was employed to adjust the significance level. All statistical tests were performed with Prism 10 (GraphPad Software). Data are presented as mean ± S.E.M., or Tukey’s box plot (with the box representing the lower quartile, median, and upper quartile, the whiskers extending to the most extreme data points not considered outliers, and the individual data points representing outliers).

### AI use

ChatGPT (OpenAI) was used to assist with MATLAB code implementation and manuscript editing. The author reviewed and verified the resulting code and text and takes full responsibility for the scientific content of this work.

## Data availability

All data that support the findings of this study are available from the corresponding author upon reasonable request.

## Code availability

The MATLAB implementation of cFTTC, together with a demonstration script, example dataset, and documentation, will be made publicly available upon journal publication. Other custom scripts used for data analysis and computer simulation are available from the corresponding author upon reasonable request.

## Acknowledgements

This work was supported by funding from the National Institutes of Health (NIH) under award R21EB034930 and the University of Arkansas Chancellor’s Innovation and Collaboration Fund. The content is solely the responsibility of the author and does not necessarily represent the official views of the National Institutes of Health.

## Author Contributions

J.Z. conceived the study, designed and performed computer simulations, analyzed data, developed the computational method, and wrote the manuscript.

