## Supplemental figures for "Support-Constrained Fourier Transform Traction Cytometry for Accurate and Efficient Cellular Traction Measurements"


Jian Zhang

Department of Biomedical Engineering, University of Arkansas, 790 W. Dickson St, Fayetteville, AR 72701

Email: jianz@uark.edu

### Supplementary Figures

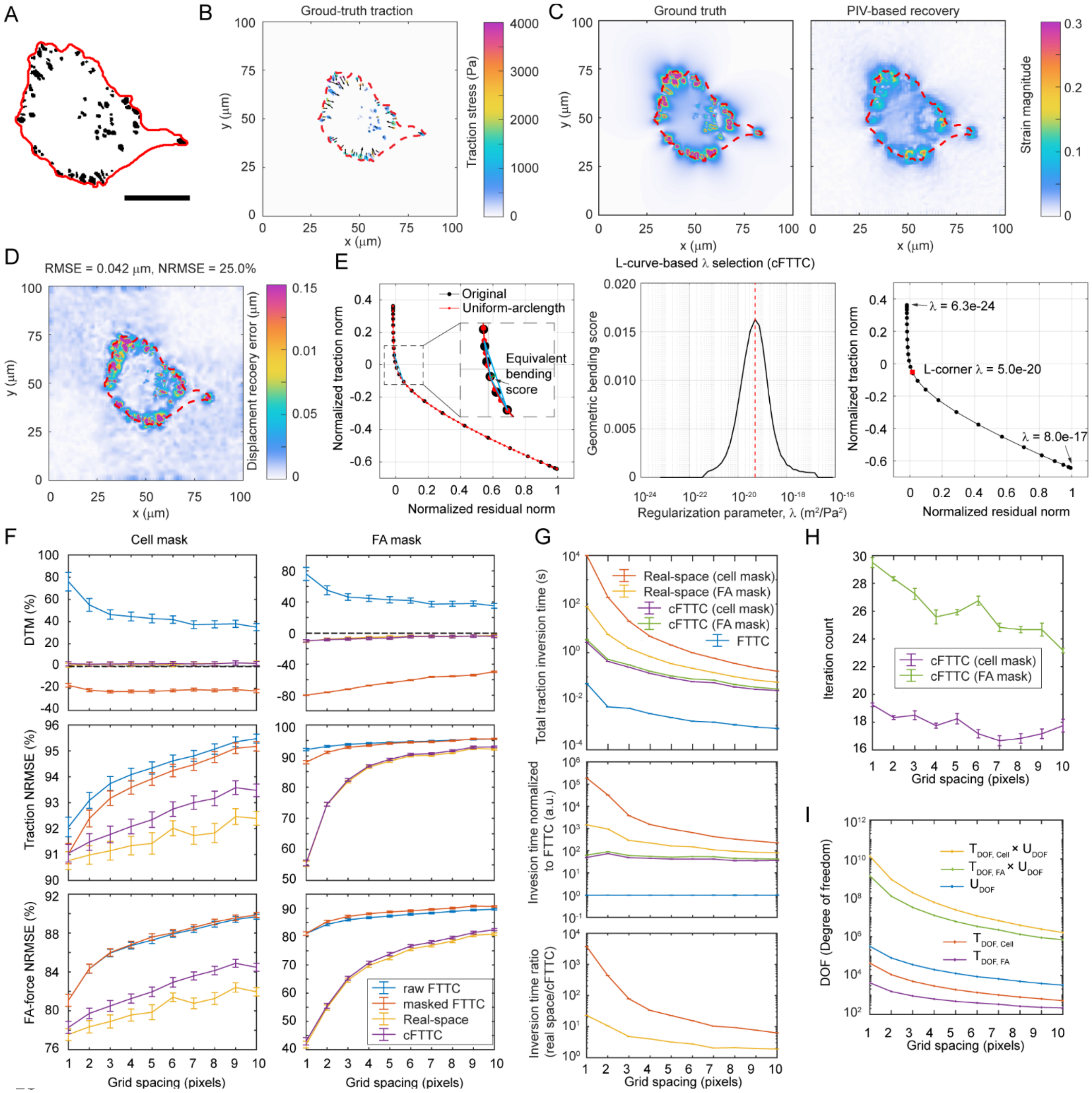


**Figure S1. Traction reconstruction accuracy and computational performance for a synthetic cell with experimentally derived cell and FA morphology.** (**A**) Segmented FAs (black) in a migrating RPE-1 cell used for traction force simulation and reconstruction. (**B**) Ground-truth traction stress distribution in a typical simulation with a prescribed maximum FA force of 10 nN. The cell is placed in the full $100 \times 100\ \mu m^2$ ($400 \times 400$ pixel) computational domain, with arrows indicating the force vectors assigned to each FA. (**C-D**) Heatmaps of ground-truth and PIV-recovered strain magnitude (C) and displacement recovery errors (D) corresponding to (B). (**E**) A typical example of using an L-curve to find the optimal regularization parameter used in the cFTTC traction reconstruction, corresponding to Figure 1C. Left, original (black) and uniform-arclength resampled (red) normalized L-curve with a schematic showing the triangle-based geometric bending score calculation at a resampled point on the curve; middle, bending score as a function of regularization parameter with a dashed red line indicating the optimal regularization parameter at the L-curve corner; right, identified corner of the normalized L-curve. (**F-I**) Traction reconstruction errors (F), reconstruction times (G), cFTTC iteration count (H), and numbers of DOFs (I) as functions of grid spacing. $T_{DOF}$ and $U_{DOF}$ denote the numbers of DOFs within the traction support and in the displacement grid, respectively. Dashed/solid red outlines indicate the cell boundary. Data are pooled from three independent simulation realizations, each with four different prescribed maximum FA force levels (1, 4, 7, and 10 nN), with N = 12 total simulations for each reconstruction algorithm group at each grid spacing. Error bars represent S.E.M. Scale bar, 20 μm.

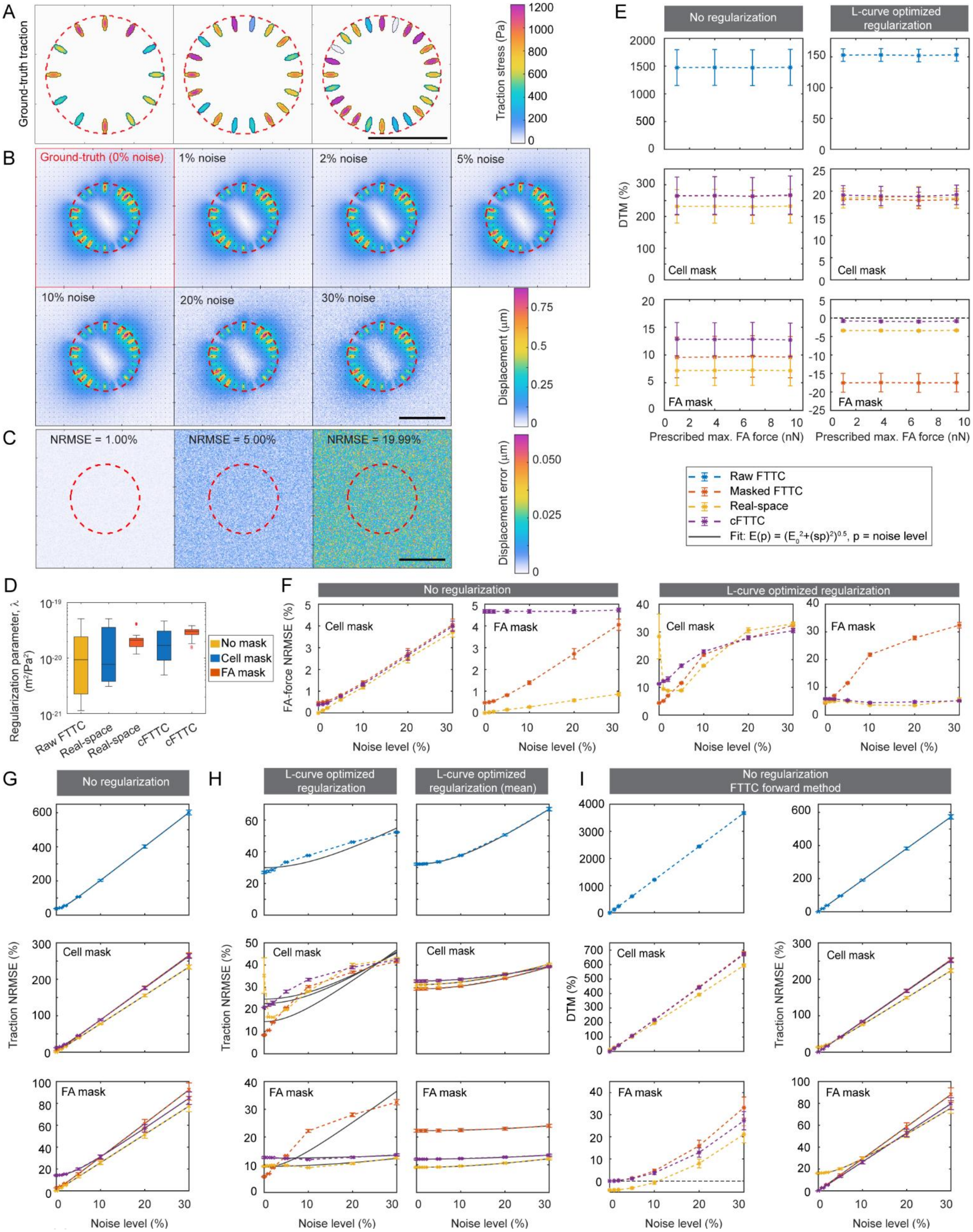


A
Ground-truth traction
Traction stress (Pa)
1200
1000
800
600
400
200
0
B
Ground-truth (0% noise)
1% noise
2% noise
5% noise
10% noise
20% noise
30% noise
Displacement (μm)
0.75
0.5
0.25
0
C
NRMSE = 1.00%
NRMSE = 5.00%
NRMSE = 19.99%
Displacement error (μm)
0.050
0.025
0
D
Regularization parameter, λ ($m^2/Pa^2$)
$10^{-19}$
$10^{-20}$
$10^{-21}$
Raw FTTC
Real-space
Real-space
cFTTC
cFTTC
No mask
Cell mask
FA mask
E
No regularization
L-curve optimized regularization
DTM (%)
2000 1500 1000 500 0
150 100 50 0
Cell mask
300 200 100 0
Cell mask
25 20 15 10 5 0
FA mask
20 15 10 5 0
FA mask
5 0 -5 -10 -15 -20 -25
0 2 4 6 8 10
Prescribed max. FA force (nN)
0 2 4 6 8 10
Prescribed max. FA force (nN)
Raw FTTC
Masked FTTC
Real-space
cFTTC
Fit: $E(p) = (E_0^2+(sp)^2)^{0.5}$, p = noise level
F
No regularization
L-curve optimized regularization
FA-force NRMSE (%)
Cell mask
5 4 3 2 1 0
FA mask
5 4 3 2 1 0
Cell mask
40 30 20 10 0
FA mask
40 30 20 10 0
0 10 20 30
Noise level (%)
0 10 20 30
Noise level (%)
0 10 20 30
Noise level (%)
0 10 20 30
Noise level (%)
G
No regularization
Traction NRMSE (%)
600 400 200 0
Cell mask
300 200 100 0
FA mask
100 80 60 40 20 0
0 10 20 30
Noise level (%)
H
L-curve optimized regularization
L-curve optimized regularization (mean)
Traction NRMSE (%)
60 40 20 0
Cell mask
50 40 30 20 10 0
Cell mask
FA mask
40 30 20 10 0
FA mask
0 10 20 30
Noise level (%)
0 10 20 30
Noise level (%)
I
No regularization
FTTC forward method
DTM (%)
4000 3000 2000 1000 0
Cell mask
700 600 500 400 300 200 100 0
FA mask
40 30 20 10 0
0 10 20 30
Noise level (%)
Traction NRMSE (%)
600 400 200 0
Cell mask
300 200 100 0
FA mask
100 80 60 40 20 0
0 10 20 30
Noise level (%)

**Figure S2. Traction reconstruction accuracy under homogeneous Gaussian displacement noise.** (**A**) Ground-truth traction stress distribution for typical simulations in a 30-μm-diameter synthetic cell with 12, 18 and 24 evenly spaced peripheral FAs and a prescribed maximum FA force of 4 nN. (**B**) Ground-truth (0% noise) and Gaussian-noise-added displacement heatmaps with overlaid displacement vectors corresponding to the 24-FA simulation in (A) in the 240 × 240-pixel computational domain (60 × 60 $μm^2$). Scale bar, 20 μm. (**C**) Heatmaps of the actual errors in displacement added at selected target noise levels (1%, 5%, and 20%). (**D**) Distribution of L-curve-selected regularization parameters. N = 72 simulations for each group. (**E**) Traction reconstruction errors are independent of the prescribed maximum FA force under the tested Gaussian displacement-noise conditions. N = 18 simulations for each data point. (**F-I**) Traction reconstruction error comparison of different algorithms as a function of noise level. N = 12 simulations for each data point. F, FA-force NRMSE with and without regularization; G, Traction NRMSE without regularization with noise-scaling fitting; H, Traction NRMSE with noise-scaling fitting with regularization parameter selected for each simulation (left) and with mean regularization parameter selected across noise levels (right); I, DTM and Traction NRMSE when the FTTC forward method is used to generate ground truth displacement. Dashed red outlines indicate the cell boundary. Black outlines indicate FAs. Data are pooled from independent simulations with four different prescribed maximum FA force levels (1, 4, 7, and 10 nN), three different FA numbers (12, 18, and 24), and six different non-zero noise levels (1, 2, 5, 10, 20, and 30%). Error bars represent S.E.M. Scale bar, 20 μm.

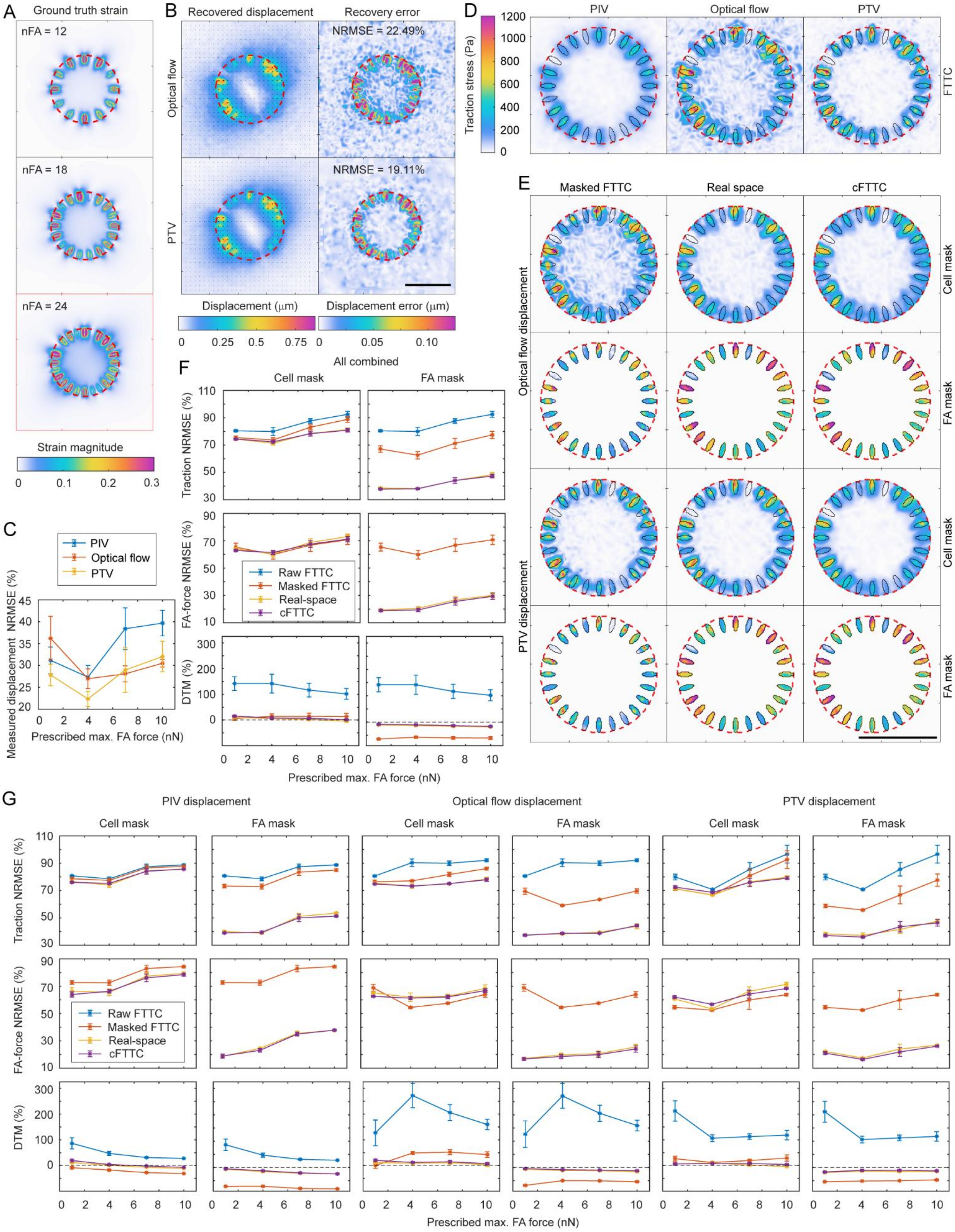

A
Ground truth strain
nFA = 12
nFA = 18
nFA = 24
Strain magnitude
0 0.1 0.2 0.3
B
Recovered displacement
Recovery error
Optical flow
PTV
NRMSE = 22.49%
NRMSE = 19.11%
Displacement (μm)
0 0.25 0.5 0.75
Displacement error (μm)
0 0.05 0.10
C
PIV
Optical flow
PTV
Measured displacement NRMSE (%)
45 40 35 30 25 20
0 2 4 6 8 10
Prescribed max. FA force (nN)
D
Traction stress (Pa)
1200 1000 800 600 400 200 0
PIV
Optical flow
PTV
FTTC
E
Masked FTTC
Real space
cFTTC
Optical flow displacement
PTV displacement
Cell mask
FA mask
Cell mask
FA mask
F
All combined
Cell mask
FA mask
Traction NRMSE (%)
110 90 70 50 30
FA-force NRMSE (%)
90 70 50 30 10
Raw FTTC
Masked FTTC
Real-space
cFTTC
DTM (%)
300 200 100 0
0 2 4 6 8 10
0 2 4 6 8 10
Prescribed max. FA force (nN)
G
PIV displacement
Optical flow displacement
PTV displacement
Cell mask
FA mask
Cell mask
FA mask
Cell mask
FA mask
Traction NRMSE (%)
110 90 70 50 30
FA-force NRMSE (%)
90 70 50 30 10
Raw FTTC
Masked FTTC
Real-space
cFTTC
DTM (%)
300 200 100 0
0 2 4 6 8 10
0 2 4 6 8 10
0 2 4 6 8 10
0 2 4 6 8 10
0 2 4 6 8 10
0 2 4 6 8 10
Prescribed max. FA force (nN)

**Figure S3. Traction reconstruction accuracy under realistic displacement recovery errors.** (**A**) Ground-truth strain magnitude distributions corresponding to the simulations in Figure S2A. (**B**) Heatmaps of optical-flow- and PTV-recovered (left) displacements overlaid with displacement vectors and displacement recovery errors (right) corresponding to the 24-FA simulation in (A). (**C**) Displacement recovery errors as a function of prescribed maximum FA force levels. N = 3 simulations for each data point. (**D-E**) Traction stress heatmaps reconstructed from raw FTTC (D) and Masked FTTC, real-space TFM, cFTTC (E), corresponding to the recovered displacement in (B) and Figure 3C. (**F-G**) Traction reconstruction error comparison of different algorithms as a function of prescribed maximum FA force levels, for all displacement recovery methods combined (F, N = 9 simulations for each data point) or shown separately (G, N = 3 simulations for each data point). Dashed red outlines indicate the cell boundary. Black outlines indicate FAs. Data are pooled from independent simulations with four different prescribed maximum FA force levels (1, 4, 7, and 10 nN), three different FA numbers (12, 18, and 24), and three different displacement recovery methods (PIV, optical flow, and PTV). Error bars represent S.E.M. Scale bar, 20 µm.

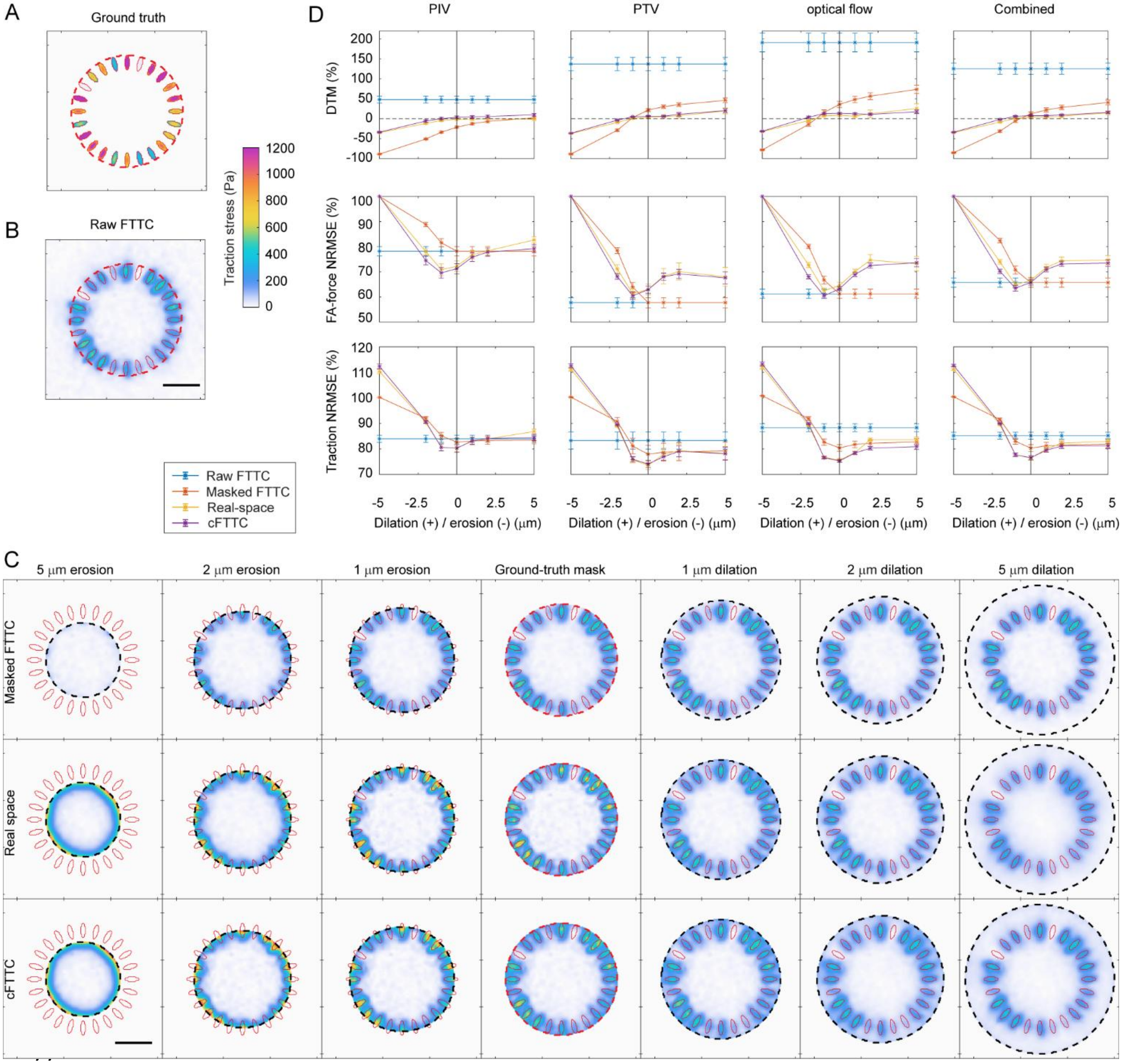


**Figure S4. Effects of cell-mask dilation and erosion on traction reconstruction accuracy.** (**A**) Ground-truth traction stress distribution corresponding to the simulation shown in Figure 2A. (**B**) Traction stress heatmap reconstructed from raw FTTC with PIV-based displacement recovery corresponding to (A). (**C**) Traction stress heatmaps reconstructed from Masked FTTC, real-space TFM, cFTTC, with PIV-based displacement recovery corresponding to (A), under different degrees of cell mask dilation or erosion. (**D**) Traction reconstruction error comparison of different algorithms as a function of mask perturbation, for all displacement recovery methods combined ($N = 36$ simulations for each data point) or shown separately ($N = 12$ simulations for each data point). Red outlines indicate the ground-truth mask, whereas black outlines indicate the perturbed masks. Data are pooled from independent simulations with four different prescribed maximum FA force levels (1, 4, 7, and 10 nN), three different FA numbers (12, 18, and 24), and three different displacement recovery methods (PIV, optical flow, and PTV). Error bars represent S.E.M. Scale bar, 10 μm.

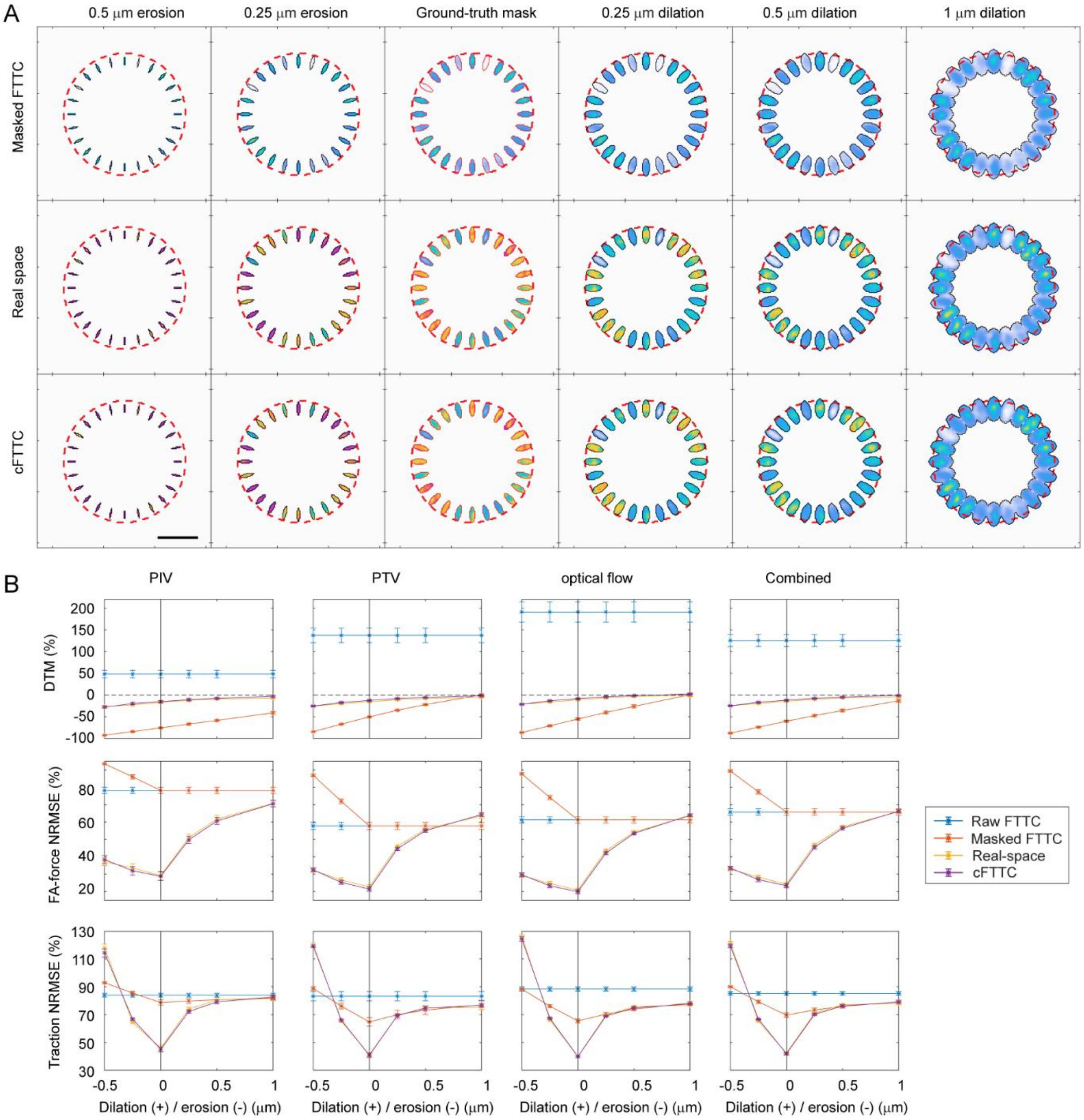


**Figure S5. Effects of FA-mask dilation and erosion on traction reconstruction accuracy.** (**A**) Traction stress heatmaps reconstructed from Masked FTTC, real-space TFM, cFTTC, with PIV-based displacement recovery corresponding to Figure S4A, under different degrees of FA mask dilation or erosion. (**B**) Traction reconstruction error comparison of different algorithms as a function of mask perturbation, for all displacement recovery methods combined ($N = 36$ simulations for each data point) or shown separately ($N = 12$ simulations for each data point). Red outlines indicate the ground-truth mask, whereas black outlines indicate the perturbed masks.

Data are pooled from independent simulations with four different prescribed maximum FA force levels (1, 4, 7, and 10 nN), three different FA numbers (12, 18, and 24), and three different displacement recovery methods (PIV, optical flow, and PTV). Error bars represent S.E.M. Scale bar, 10 μm.

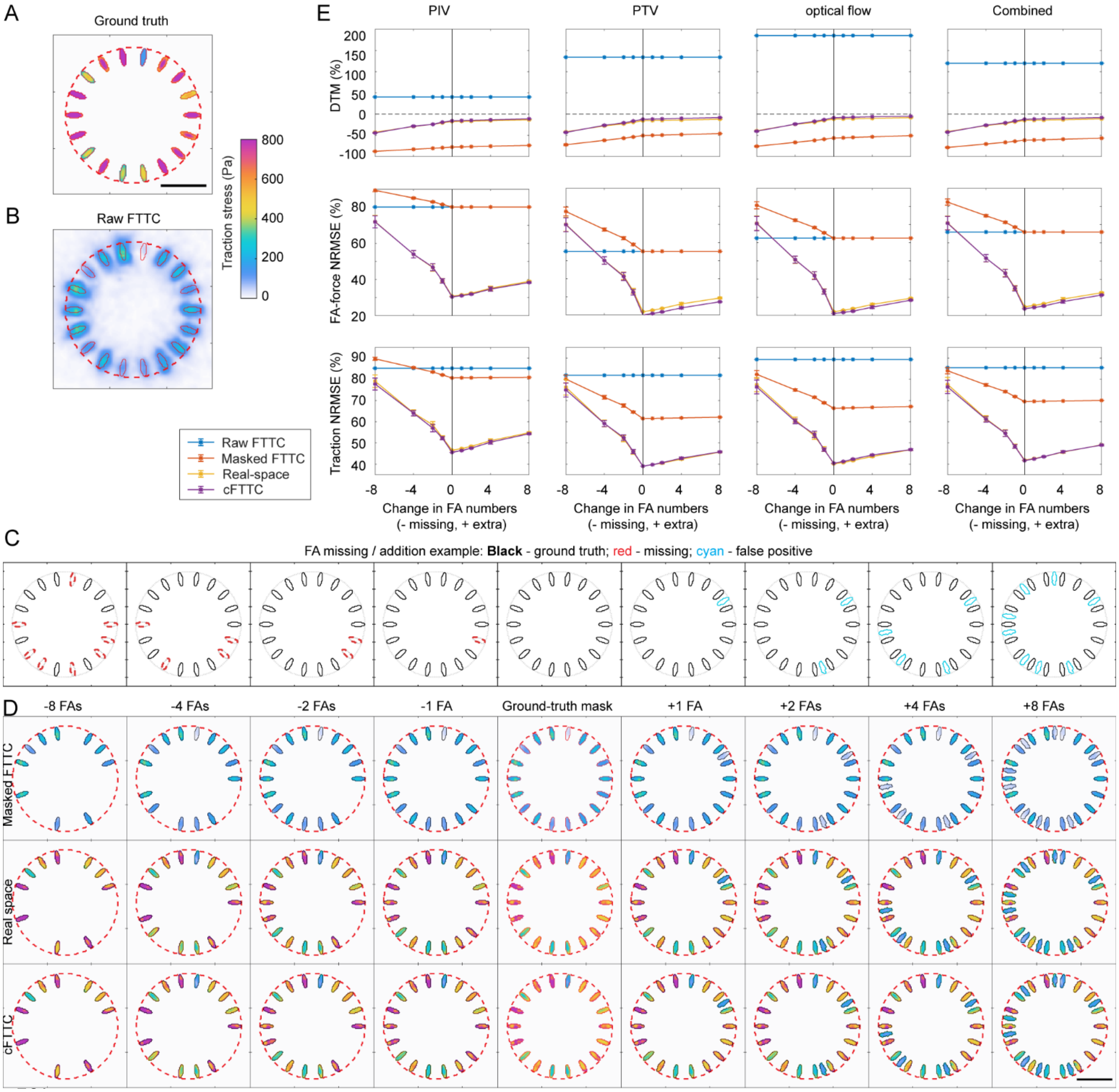


**Figure S6. Effects of missing and false-positive FAs on traction reconstruction accuracy.** (**A**) Ground-truth traction stress distribution corresponding to the simulation shown in Figure 4H. (**B**) Traction stress heatmap reconstructed from raw FTTC with PIV-based displacement recovery corresponding to (A). (**C**) An example of missing FA or false-positive FA perturbation to the FA mask. (**D**) Traction stress heatmaps reconstructed from Masked FTTC, real-space TFM, cFTTC, with

PIV-based displacement recovery corresponding to ground-truth traction in (A) and perturbed FA mask in (C). (**E**) Traction reconstruction error comparison of different algorithms as a function of mask perturbation, for all displacement recovery methods combined (N = 36 simulations for each data point) or shown separately (N = 12 simulations for each data point). Red outlines indicate the ground-truth mask, whereas black outlines indicate the perturbed masks. Data are pooled from three independent random simulations, each with four different prescribed maximum FA force levels (1, 4, 7, and 10 nN), and three different displacement recovery methods (PIV, optical flow, and PTV). Error bars represent S.E.M. Scale bar, 10 µm.

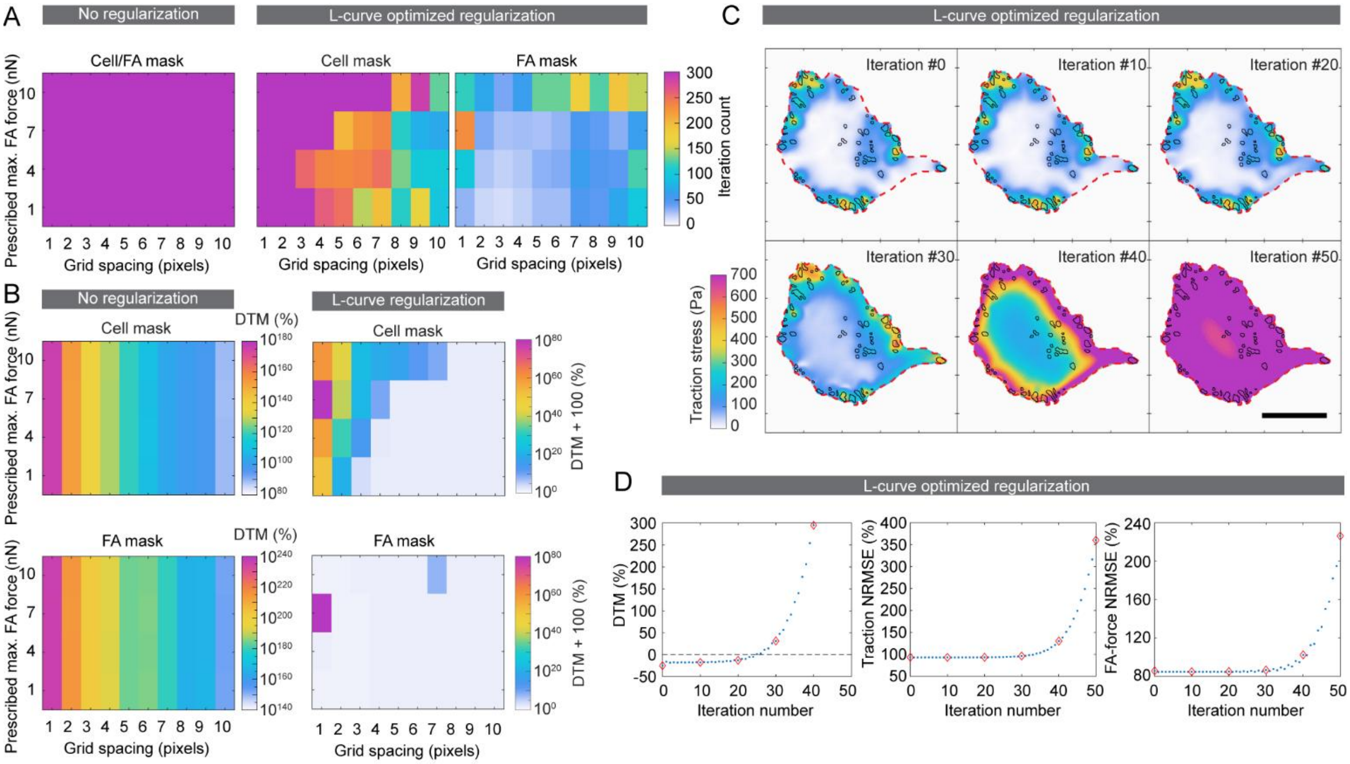


**Figure S7. Divergence of Butler-style iterative FTTC.** (**A-B**) Heatmaps of mean iteration counts (A) and mean DTM values (B) as functions of prescribed maximum FA force level and grid spacing, without regularization or with L-curve-optimized regularization. Iterations were terminated upon convergence or upon reaching the maximum of 300 iterations. For regularized reconstructions, DTM values were shifted by 100 percentage points for logarithmic visualization. N = 3 simulations for each condition. (**C-D**) Traction stress heatmaps at selected iterations (C) and the evolution of reconstruction errors across iterations (D) for a representative diverging example with a prescribed maximum FA force of 10 nN and reconstruction grid spacing of 3 pixels (0.75 μm), corresponding to the ground-truth traction shown in Figure 1A. Iteration #0 corresponds to the masked FTTC result. Scale bar, 20 μm.
